# From eDNA Observations to Essential Variables and Policy-Relevant Indicators for Marine Biodiversity Monitoring

**DOI:** 10.64898/2026.12.15.774237

**Authors:** Pedro C. Junger, Mads Reinholdt Jensen, Jennifer L. Beatty, Luís Afonso, Gladys Ventre, Laura Khim, Emilie Boulanger, Joanna Warwick-Dugdale, Hanneloor Heynderickx, Saara Suominen, Fabrice Not, Michael Cunliffe, Isabel Sousa Pinto, Ana Mafalda Correia, Catarina Magalhães, Aubrie B. Onoufriou, Iveta Matejusová, Daniele Bellardini, Maria Concetta Eliso, Domenico DʹAlelio, Raffaella Casotti, Kim Præbel, Nicolas Pade, Stephen Formel, Daniel Kumazawa Morais, Lucie Zinger, Chris Bowler

## Abstract

Environmental DNA (eDNA)-based approaches can provide scalable, standardized tools for marine biodiversity monitoring, yet their integration into established observing and policy frameworks remains limited. Here, we demonstrate how eDNA datasets can be transformed into standardized observational products aligned with Global Ocean Observing System Biology and Ecosystems Essential Ocean Variables (GOOS BioEco EOVs), and examine their potential contributions to Essential Biodiversity Variables (EBVs) and policy-relevant indicators under the EU Marine Strategy Framework Directive (MSFD), Water Framework Directive (WFD), and EU Habitats Directive. Using four case studies – three coastal time-series spanning the Western English Channel, Mediterranean Sea, and Arctic Norwegian coast, and a cetacean survey from the Portuguese Atlantic coast – we generated multi-taxa eDNA-based BioEco EOVs covering phytoplankton, potentially harmful algae, fish, marine mammals, and invasive species, standardized using Darwin Core terms. These EOVs serve as standardized building blocks for EBVs, linking raw eDNA observations to policy-relevant biological indicators. Across case studies, eDNA metabarcoding captured seasonal phytoplankton dynamics and potentially harmful algal taxa relevant to eutrophication assessments. It also revealed temporal variation in fish diversity and community composition and detected cetacean species protected under the Habitats Directive. Targeted droplet digital PCR (ddPCR) assays quantified European anchovy eDNA, a molecular proxy for fish abundance, supporting regional indicator frameworks. Finally, eDNA data detected OSPAR-listed invasive species and multiple IUCN Red List fish species, demonstrating potential value in data-deficient areas. Altogether, these results demonstrate that eDNA-based EOVs offer a practical, harmonized pathway toward more comprehensive and efficient marine biodiversity monitoring aligned with European and international policy frameworks.

## 1. Introduction

Continuous, standardised biodiversity data are fundamental for identifying and understanding ecosystem change, guiding conservation decisions, and evaluating the effectiveness of environmental policies (Strange et al. 2024). Biomonitoring programmes provide essential information on species distributions, community dynamics, and ecosystem responses to both natural variability and anthropogenic pressures. Yet the volume and spatial scope of biodiversity data required to meet current policy ambitions far exceed what conventional, field-based methods alone can deliver (Leadley et al. 2022). Traditional monitoring approaches are labour-intensive, taxonomically constrained, and typically restricted to well-sampled localities, leaving broad spatial, temporal, and taxonomic gaps in our understanding of biodiversity change (Bax et al. 2019; Jetz et al. 2019). In this context, new scalable, standardized, technology-enabled observation systems may support effective biodiversity monitoring and ecosystem management at regional to global scales (Hartig et al. 2023).

Environmental DNA (eDNA) – considered here in its broad sense to include DNA obtained from whole organisms, tissue fragments, and genetic material released by organisms into their environment (Pawlowski et al. 2020, Rodriguez-Ezpeleta et al. 2021) – offers a scalable, non-invasive complement to conventional biodiversity surveys (Taberlet et al. 2018, Bálint et al. 2018). Through metabarcoding and targeted single-species assays such as droplet digital PCR (ddPCR), eDNA enables the detection of organisms across multiple taxonomic groups, from microbes and phytoplankton to fish and marine mammals, from a single water sample (Taberlet et al. 2018). Despite rapid methodological progress (e.g., Valentini et al. 2016; Leese et al. 2018), the integration of eDNA outputs into standardized observation frameworks and policy-relevant indicator systems remains limited (Hering et al. 2018, Pawlowski et al. 2018, Kissling et al. 2026).

Two complementary frameworks provide the conceptual scaffolding for translating raw biodiversity observations into actionable information. The Global Ocean Observing System (GOOS) defines Essential Ocean Variables (EOVs), including Biology and Ecosystem (BioEco) EOVs, as a shared foundation of priority measurements needed to describe ocean state and change, enabling interoperability across national and regional monitoring systems (Muller-Karger et al. 2018). Parallel to this, the Group on Earth Observations Biodiversity Observation Network (GEO BON) has developed Essential Biodiversity Variables (EBVs) (Pereira et al. 2013), a harmonized set of biodiversity metrics that can be consistently measured, compared, and integrated to assess progress towards international targets such as the Kunming-Montreal Global Biodiversity Framework (Dajka et al. 2025, Kissling et al. 2026). In practice, BioEco EOVs can function as building blocks for EBVs: EOVs supply foundational observational products that, when combined with modelling and sufficient spatio-temporal coverage, can be synthesized into EBV-level data products describing biodiversity change across genes, populations, communities, or ecosystems (Martín Míguez et al. 2026). Recent revisions of the GOOS BioEco EOV specification sheets explicitly recognize DNA-based observations among the approaches applicable to marine biodiversity monitoring. These specifications also identify associated sampling and metadata requirements, providing a framework for integrating molecular observations into standardized marine biodiversity monitoring.

Within the European Union (EU), marine biodiversity and ecosystem monitoring is governed by a suite of interlocking legislative frameworks. The Water Framework Directive (WFD, 2000/60/EC) requires assessment of ecological status in coastal and inland waters through Biological Quality Elements (BQEs) including phytoplankton, benthic invertebrates, and fish (EEA 2018). The Marine Strategy Framework Directive (MSFD, 2008/56/EC) extends this to the broader marine environment, defining good environmental status across descriptors covering biodiversity (D1), non-indigenous species (D2), commercial fish (D3), food webs (D4), and eutrophication (D5) (Danovaro et al. 2016). The EU Habitats Directive (HD) identifies species of community interest, including several marine mammals requiring the designation of Special Areas of Conservation (SACs) (Council Directive 92/43/EEC, European Council 1992). Regional conventions, such as the Oslo–Paris Commission (OSPAR) for the Northeast Atlantic (OSPAR 2021), the United Nations Environment Programme – Mediterranean Action Plan (UNEP-MAP 2016) for the Mediterranean Sea, and the Helsinki Commission (HELCOM) for the Baltic Sea (HELCOM 2023a,b), coordinate monitoring through regionally tailored indicator frameworks. Collectively, these instruments generate substantial demand for timely, standardized, and spatially comprehensive biodiversity data that conventional monitoring alone cannot supply (Pawlowski et al. 2018; Borja et al. 2016).

Despite demonstrable potential, there is still a scarcity of practical examples translating eDNA outputs into GOOS-compliant EOVs. To be operationally relevant, these eDNA outputs must meet the three interlinked criteria: (i) a reproducible *technical-to-ecological transformation*, whereby processed eDNA data is converted into BioEco EOVs; (ii) *ecological consistency*, whereby eDNA-derived signals align with independent ecological expectations (e.g., seasonality, spatial gradients, or population dynamics) without requiring validation against parallel conventional sampling; and (iii) *standardisation and interoperability*, whereby outputs are formatted to interoperable global standards (e.g., Darwin Core maintained by Biodiversity Information Standards [TDWG]) and can be mapped directly onto the categories required by conservation and legislative frameworks (e.g., International Union for Conservation of Nature [IUCN] Red List criteria and EU directive descriptors).

Here, we address this gap using four eDNA-based case-study datasets from European coastal regions, comprising three time-series and a dedicated cetacean survey. First, we generate eDNA-based EOVs across multiple taxonomic groups – phytoplankton, harmful algal bloom (HAB) taxa, fish, marine mammals, and invasive species – and format them to the Darwin Core (DwC) standard for deposition in public repositories, thereby maximising their reuse by stakeholders. Second, we assess the potential of these EOVs to serve as building blocks for EBVs and as standardized inputs to biological indicators required under the WFD, MSFD, HD, OSPAR, UNEP-MAP, and the IUCN Red List. Crucially, the objective of this study is not to benchmark eDNA against traditional monitoring methods or to assess data congruency. Rather, we evaluate whether eDNA-derived data can independently inform specific EOVs/EBVs by providing ecologically meaningful and actionable insights into (i) seasonal phytoplankton dynamics and harmful algae relevant for eutrophication assessments, (ii) temporal dynamics in fish diversity and community composition, (iii) detections of species protected under the HD, (iv) quantification of indicator species, and (v) information for data-deficient taxa and areas.

## 2. Material and Methods

### 2.1 Case-study datasets

Four case-study datasets were selected to generate eDNA-based BioEco EOVs (Table 1), with their corresponding EOV sub-variables and potential EBV applications summarized in Supplementary Table S1. Together, these case studies cover four European coastal regions and six eDNA approaches (five metabarcoding markers and one targeted ddPCR assay) encompassing diverse taxonomic groups, including phytoplankton, invertebrates, fish and marine mammals. The sampling designs and laboratory protocols are summarized in Supplementary Table S2. Raw sequencing data, processed datasets, sample-level metadata, and experimental protocols are available through the original data repositories and associated publications, with the corresponding accession numbers and persistent identifiers provided in the Data Availability section.

**Table 1.**
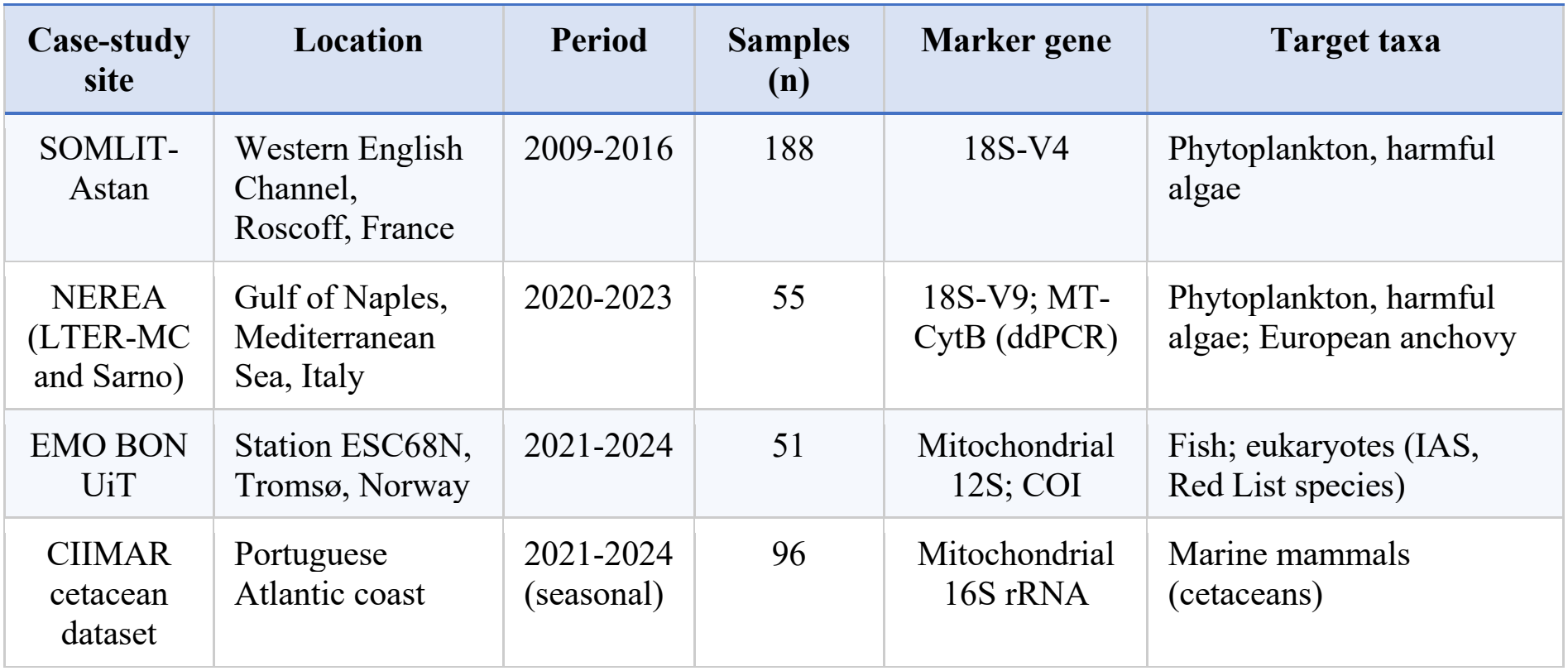
Overview of the four marine eDNA case-study datasets used to generate observational products aligned with GOOS Biology and Ecosystems Essential Ocean Variables (BioEco EOVs). IAS = invasive alien species. Their corresponding EOV sub-variables and potential EBV applications are summarized in Supplementary Table S1. The standardized EOV datasets are available on Zenodo: (https://doi.org/10.5281/zenodo.25240355; Junger et al. 2026)

| **Case-study site** | **Location** | **Period** | **Samples (n)** | **Marker gene** | **Target taxa** |
|---|---|---|---|---|---|
| SOMLIT-Astan | Western English Channel, Roscoff, France | 2009-2016 | 188 | 18S-V4 | Phytoplankton, harmful algae |
| NEREA (LTER-MC and Sarno) | Gulf of Naples, Mediterranean Sea, Italy | 2020-2023 | 55 | 18S-V9; MT-CytB (ddPCR) | Phytoplankton, harmful algae; European anchovy |
| EMO BON UiT | Station ESC68N, Tromsø, Norway | 2021-2024 | 51 | Mitochondrial 12S; COI | Fish; eukaryotes (IAS, Red List species) |
| CIIMAR cetacean dataset | Portuguese Atlantic coast | 2021-2024 (seasonal) | 96 | Mitochondrial 16S rRNA | Marine mammals (cetaceans) |

#### SOMLIT-Astan

Surface seawater samples were collected biweekly at Station Astan (∼3.5 km off Roscoff, France) from 2009 to 2016 as part of the Service d’Observation en Milieu Littoral (SOMLIT) monitoring network (Caracciolo et al. 2022). The 18S rRNA gene V4 metabarcoding dataset comprised two plankton size fractions 0.2–3 µm and >3 µm (Henry et al. 2023). Both size fractions were considered for phytoplankton-related EOVs, whereas analyses of potentially harmful algal taxa focused on the >3 µm fraction, which captures most of the potentially harmful taxa of interest. The dataset was used to generate phytoplankton and harmful algal bloom (HAB) EOVs (Table S1).

#### NEREA

The Naples Ecological REsearch for Augmented observatories (NEREA), operated by the Stazione Zoologica Anton Dohrn (SZN) in the Gulf of Naples, Mediterranean Sea, includes two sampling sites considered in this study (Campese et al. 2024): (i) the Long-Term Ecological Research station MareChiara (LTER-MC), which provides a multi-year plankton time-series, and (ii) the Sarno station, located near the mouth of the Sarno River, an area strongly influenced by riverine inputs of nutrients and pollutants (Baldantoni et al. 2018). Seawater samples collected approximately monthly between January 2020 and December 2023 were analysed using 18S rRNA gene V9 metabarcoding (D’Alelio et al. 2026) to generate HAB-related EOVs (Table S1). Additionally, ddPCR assays targeting *Engraulis encrasicolus* (European anchovy) were applied to seawater samples collected between January 2020 and August 2021 (Eliso et al. 2026a, 2026b), providing quantitative molecular proxies for fish abundance EOVs (Table S1).

#### EMO BON UiT genomic observatory

Station ESC68N (68.93°N, 17.13°E), operated by UiT The Arctic University of Norway in the Tromsø region, is a biodiversity monitoring station within the European Marine Omics Biodiversity Observation Network (EMO BON; Santi et al. 2023). Seawater samples were collected at 2 m depth between August 2021 and August 2024. Mitochondrial 12S rRNA gene and cytochrome c oxidase subunit I (COI) metabarcoding were used to characterize fish communities and broader eukaryotic diversity, respectively. These datasets were used to generate fish diversity EOVs, invasive alien species (IAS) distribution EOVs, and fish species of conservation concern EOVs (Table S1).

#### CIIMAR cetacean dataset

Surface seawater samples were collected along the Portuguese Atlantic coast during seasonal surveys (ATLANTIDA summer and winter campaigns, 2021-2024), coordinated by the Centro Interdisciplinar de Investigação Marinha e Ambiental (CIIMAR). Sampling stations were located along survey transects, 2 and 12 nautical miles offshore (Afonso et al. 2024). Mitochondrial 16S rRNA gene metabarcoding was used to characterize cetacean occurrence and generate marine mammal distribution EOVs (Table S1). Molecular detections were compared with concurrent visual line-transect surveys conducted along the same routes.

### 2.2 eDNA workflows

The molecular approaches used across the four case studies are described below, with the corresponding sampling and laboratory protocols summarized in Supplementary Table S2. Primer combinations, taxonomic reference databases, and bioinformatic pipelines are detailed in Supplementary Tables S3–S5, respectively.

#### 18S rRNA metabarcoding

Phytoplankton and potentially harmful algal communities were characterized using 18S rRNA gene metabarcoding targeting the V4 (Stoeck et al. 2010) and V9 (Amaral-Zettler et al. 2009) regions at SOMLIT-Astan and NEREA, respectively. Both datasets were generated using Illumina MiSeq sequencing, following the laboratory protocols described by Caracciolo et al. (2022) and Bellardini et al. (2024). For SOMLIT-Astan, the ASV table published by Henry et al. (2025; SEANOE, v1.1.0) was used. It was produced with nf-core/ampliseq 2.13: primers were removed with Cutadapt (Martin 2011), ASVs were inferred with DADA2 (Callahan et al. 2016), and taxonomy was assigned with the DADA2 classifier against PR2 v5.0.0 (Guillou et al. 2013). For NEREA, the 18S-V9 sequences were processed using a DADA2-based workflow following Bellardini et al. (2024), with taxonomic assignments for the 2021–2023 dataset performed using BLAST against PR2 v4.14. Further bioinformatic details are provided in Supplementary Tables S4–S5. Phytoplankton ASVs were identified through taxonomic filtering to distinguish phytoplankton from other protists. Potentially harmful algal species were identified using HAB trait annotations provided in PR2 (v5.1.1), derived from the IOC-UNESCO Taxonomic Reference List of Harmful Microalgae, maintained jointly by the IOC Harmful Algal Bloom Programme and the World Register of Marine Species (WoRMS; Lundholm et al. 2009 onwards; https://www.marinespecies.org/hab). To account for the limited species-level taxonomic resolution of the 18S-V4 and 18S-V9 markers, complementary genus-level analyses were also conducted, including all ASVs assigned to genera containing at least one species annotated as potentially harmful, regardless of their species-level identification. The scripts used for taxonomic filtering are publicly available at https://github.com/pcjunger/phyto-tax-pr2 (phytoplankton taxonomy) and https://github.com/pcjunger/eDNA-EOVs-HABs (HAB taxonomy).

#### Mitochondrial 12S and COI metabarcoding

Fish community composition and diversity were assessed using mitochondrial 12S rRNA gene metabarcoding at the EMO BON UiT ESC68N observatory, while COI metabarcoding was used to characterize broader eukaryotic diversity, including invertebrates and invasive alien species. The 12S rRNA gene was amplified using MiFish primers (Miya et al. 2015) and sequenced on an Illumina NovaSeq X Plus platform using 150 bp paired-end chemistry. The COI gene was amplified using Leray-XT primers (Wangensteen et al. 2018) and sequenced on an Illumina NovaSeq 6000 platform using 250 bp paired-end chemistry (Wangensteen et al. 2026a, 2026b). Post-PCR processing, including amplicon pooling, purification, quantification, and Illumina library preparation, is described in Wangensteen et al. (2026c). Three extraction blanks and two PCR blanks were included in the metabarcoding workflow. The MetaBarFlow pipeline was used for sequence quality assessment, denoising, and taxonomic assignment (Sigsgaard et al. 2022; Supplementary Table S5).

#### Mitochondrial 16S metabarcoding

Cetacean occurrence was assessed using mitochondrial 16S rRNA gene metabarcoding along the Portuguese Atlantic coast. Amplification was performed using MarVer3(A) primers (Valsecchi et al. 2020) in a two-step PCR protocol, followed by sequencing on an Illumina MiSeq platform (Afonso et al. 2024). PCR blanks were included to track potential contamination in the amplification. Raw sequencing data were processed using the MVeM pipeline (Afonso et al. 2026). Briefly, sequencing adapters were removed using Cutadapt v3.5 (Martin 2011), and reads were quality-filtered and denoised using DADA2 (Callahan et al. 2016) to infer ASVs. Taxonomic assignment was performed using BLASTn v2.13.0+ (Camacho et al. 2009) against a local reference database of cetacean mitochondrial genomes retrieved from NCBI’s Nucleotide database (last updated 30 December 2025). Assignments required a minimum sequence identity of 99%, an e-value threshold of 1 × 10⁻⁵, and a minimum hit coverage of 98%. The best hit per ASV was retained based on the highest Bit Score, a quality metric that represents sequence similarity. Where multiple hits shared identical top scores, a Lowest Common Ancestor (LCA) fallback approach was applied, assigning the respective ASV to a broader taxonomic level.

#### Droplet digital PCR (ddPCR)

Quantitative eDNA monitoring of *Engraulis encrasicolus* was conducted at LTER-MC using validated species-specific ddPCR assays targeting a fragment of the mitochondrial cytochrome b (mt-CytB) gene (Eliso et al. 2026a). The assays enabled quantification of target DNA copies, with results expressed as copies per litre of filtered seawater. Assay-level controls included a positive control consisting of genomic DNA (0.8 pg µL⁻¹), a molecular-grade water negative control to assess reagent contamination, and a confirmed negative environmental eDNA extract used to establish the fluorescence threshold for positive droplet discrimination. Droplet fluorescence data were processed using QuantaSoft software (Bio-Rad) to identify positive droplets and quantify target DNA concentrations. Further details of the ddPCR protocol are provided in Eliso et al. (2026a) and Supplementary Tables S2–S3.

### 2.3 Essential Variable Framework and Formatting

The eDNA-derived variables were selected based on their direct derivability from the available datasets and their alignment with GOOS BioEco EOV categories, following the revised 2026 specification sheets for Phytoplankton Biomass and Diversity, Zooplankton Biomass and Diversity, Fish Abundance and Distribution, Marine Mammal Abundance and Distribution, and Benthic Invertebrate Abundance and Distribution (GOOS 2026a–e). These specifications explicitly recognize DNA-based observations and provide guidance on the corresponding EOV sub-variables, observational approaches, and metadata requirements. The selected molecular observations were mapped to the relevant EOV components, distinguishing taxonomic occurrence and community composition from quantitative abundance estimates.

The four case studies originate from established marine biodiversity observing programmes already represented in the GOOS BioEco EOV Metadata Portal (https://bioeco.goosocean.org/): SOMLIT-Astan Plankton Observatory, Naples Ecological REsearch for Augmented observatories (NEREA), European Marine Omics Biodiversity Observation Network (EMO BON), and ATLANTIDA (CIIMAR Cetacean dataset). The portal provides information on the EOVs monitored by these programmes, their spatial and temporal coverage, observational approaches, and data availability, facilitating the discoverability and coordination of sustained marine biodiversity observations. The associated EOV Metadata Submission & Data Tool Application (https://eovmetadata.obis.org/), developed by IOC-OBIS, facilitates the standardized submission and management of observing programme metadata, with additional tools under development to support the conversion of EOV datasets into Darwin Core format for publication through OBIS.

Selected EOVs and associated sub-variables included Phytoplankton Biomass and Diversity (phytoplankton relative abundance, occurrence of potentially harmful algal taxa, and community composition), Fish Abundance and Distribution (fish community composition, diversity indices, and molecular abundance proxies), and Marine Mammal Abundance and Distribution (species occurrence and distribution) (GOOS 2026a-c). Species occurrence records were also generated for invasive alien species and IUCN Red List fishes. Among the invasive alien species, detections of *Caprella mutica* and *Schizoporella japonica* provided occurrence information relevant to the Benthic Invertebrate Abundance and Distribution EOV, while *Gonionemus vertens*, which has both planktonic and benthic life stages, was relevant to the Zooplankton Biomass and Diversity EOV (GOOS 2026d, e). The transformation of these eDNA observations into standardized EOV-aligned datasets involved harmonizing data and metadata according to the Darwin Core standard. This included standardizing sampling information (dates, geographic coordinates and depths), taxonomic occurrences, and biodiversity measurements (variable names, values and units), as well as establishing consistent links between sampling events, observations and associated measurements. These procedures are broadly applicable to other ecological datasets, whereas eDNA-derived observations additionally require documentation of molecular methods, including genetic markers, laboratory procedures and taxonomic assignment workflows, to ensure their traceability and appropriate interpretation. The resulting datasets and associated metadata were deposited in Zenodo (see Data Availability), complementing the existing observing programme information available through the GOOS BioEco EOV Metadata Portal.

The resulting EOV sub-variables are here interpreted as standardized observational products that can serve as building blocks for EBVs (Martín Míguez et al. 2026). Developing comprehensive EBV data products generally requires sufficient spatial and temporal coverage, harmonized observations, and, where appropriate, modelling workflows (Kissling et al. 2026). The EOV-derived observations presented here are therefore considered potential inputs to EBV development, which could be further integrated into regional or global biodiversity assessments with expanded sampling effort and coverage. A detailed overview of the eDNA-derived observational products, their correspondence with the revised GOOS BioEco EOV specification sheets, and their potential contributions to EBVs, including those proposed by EuropaBON (Kissling et al. 2026), is provided in Supplementary Table S1.

### 2.4 Data analyses

Statistical analyses and data visualizations were performed in R version 4.6.1 (R Core Team, 2026). Temporal and seasonal patterns in eDNA-derived variables were examined using time-series plots, seasonal summaries, and taxonomic composition analyses. For potentially HAB taxa, relative abundance was calculated as the percentage of phytoplankton reads assigned to potentially harmful taxa. Seasonal differences in HAB relative abundance and fish diversity were assessed using the Kruskal–Wallis test, followed by Dunn’s post hoc test with Bonferroni correction for multiple pairwise comparisons. Temporal and seasonal changes in HAB community composition were visualized using stacked barplots and treemaps at both species and genus levels. Genus-level analyses included all ASVs assigned to genera containing potentially harmful species, providing a broader representation of potentially HAB-associated assemblages while accounting for the limited species-level taxonomic resolution of the 18S-V4 and 18S-V9 markers.

Fish community diversity at the EMO BON UiT observatory was characterized using species richness and the Shannon diversity index, with monthly distributions examined to describe seasonal variability. Temporal variation in *Engraulis encrasicolus* eDNA concentrations at NEREA/LTER-MC was examined using droplet digital PCR (ddPCR) copy numbers and seasonal summaries.

Cetacean community composition and distribution were characterized using relative read abundances and species occurrence records, with spatial detections compared descriptively against concurrent visual surveys. Visual monitoring transects were conducted during water sampling days, following an adapted protocol from Correia et al., 2019. Records from both data streams were imported into ArcGIS Pro for spatial analysis. Similarly, the temporal occurrence of invasive alien species and IUCN Red List fishes was examined using detection plots, with invasive species records compared against existing distribution data from the Global Biodiversity Information Facility (GBIF) and iNaturalist.

Data visualizations were performed using the *ggplot2* package (Wickham, 2016). Treemaps were generated using the *treemapify* package (Wilkins, 2025). The conceptual relationships between eDNA approaches, BioEco EOVs, EOV sub-variables, and candidate EBVs were represented using an alluvial diagram generated with the *ggalluvial* package (Brunson, 2020).

## 3. Results

To evaluate the potential of eDNA observations to generate standardized and ecologically meaningful BioEco EOV products, we examined four case studies encompassing different marine communities, taxonomic groups, and molecular approaches. We first present the ecological information derived from these datasets, including community diversity and temporal dynamics, the detection of taxa of environmental and conservation concern, and targeted molecular quantification. We then examine how these observations contribute to EOV sub-variables and their potential integration into EBVs and policy-relevant biodiversity indicators. The overall workflow connecting eDNA observations to standardized Essential Variables and biodiversity monitoring frameworks is summarized in Figure 1.

**Figure 1.**
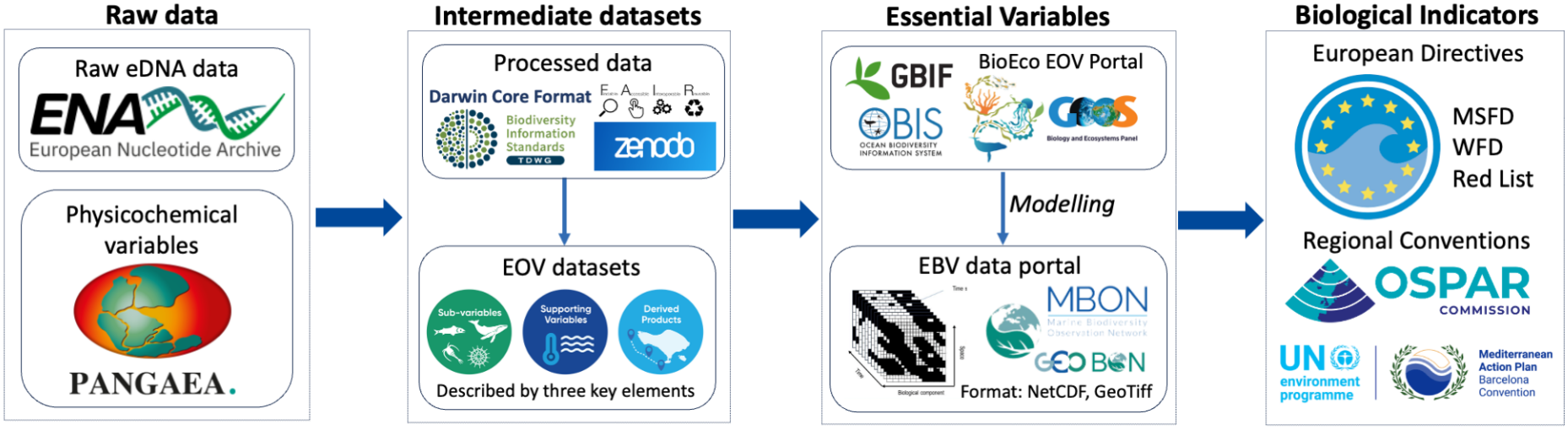
Conceptual workflow for generating eDNA-based EOVs and their links to EBVs and policy-relevant indicators. Raw eDNA data and associated physicochemical measurements are processed to produce Darwin Core-formatted occurrence data for deposition in OBIS, and BioEco EOV datasets, packaged as Frictionless Data Packages using Darwin Core terms, for deposition in Zenodo, connecting to the GOOS BioEco EOV metadata portal. These EOVs function as standardised intermediate products that can be further modelled into EBV data products (e.g., NetCDF, GeoTIFF) for the EBV Data Portal. Both EOVs and EBVs can serve as inputs to biological indicators defined under European directives (MSFD, WFD, EU Red List of Habitats) and regional conventions (OSPAR, UNEP-MAP).

### 3.1 Baseline community diversity, composition and dynamics

Phytoplankton communities at SOMLIT-Astan exhibited seasonal variation in relative abundance across the eight-year monitoring period (2009–2016) (Figure S1). Analysis of potentially harmful algal taxa, identified using the HAB trait annotations in the PR2 database, also revealed marked temporal and seasonal variation in their relative abundance and taxonomic composition (Figure 2). The proportion of phytoplankton reads assigned to potentially harmful taxa fluctuated throughout the monitoring period, with recurrent increases during spring and summer (Figure 2A). Significant seasonal differences were observed, with the highest median relative abundance in summer, significantly exceeding autumn (Figure 2B). At the genus level, potentially harmful assemblages were dominated by dinoflagellates, particularly *Gymnodinium* during winter, summer, and autumn, and *Prorocentrum* during spring (Figure 2C–D). Species-level analyses revealed substantial contributions from *Phaeocystis globosa* during winter, spring, and autumn, whereas summer assemblages showed greater contributions from *Karenia brevis* and *Pseudo-nitzschia pseudodelicatissima* (Figure S2). At NEREA Mare Chiara (2020–2023), potentially harmful taxa also exhibited considerable temporal variation, with intermittent peaks in relative abundance and overlapping distributions across seasons (Figure S3A–B). Genus-level composition varied seasonally, with substantial contributions from *Karlodinium*, *Pseudo-nitzschia*, and *Gymnodinium* (Figure S3C–D), while species-level analyses highlighted *Karlodinium veneficum*, *Karenia mikimotoi*, and *Pseudo-nitzschia delicatissima* (Figure S4). Additional genus- and species-level comparisons across the three coastal time-series are presented in Figures S5–S6.

**Figure 2.**
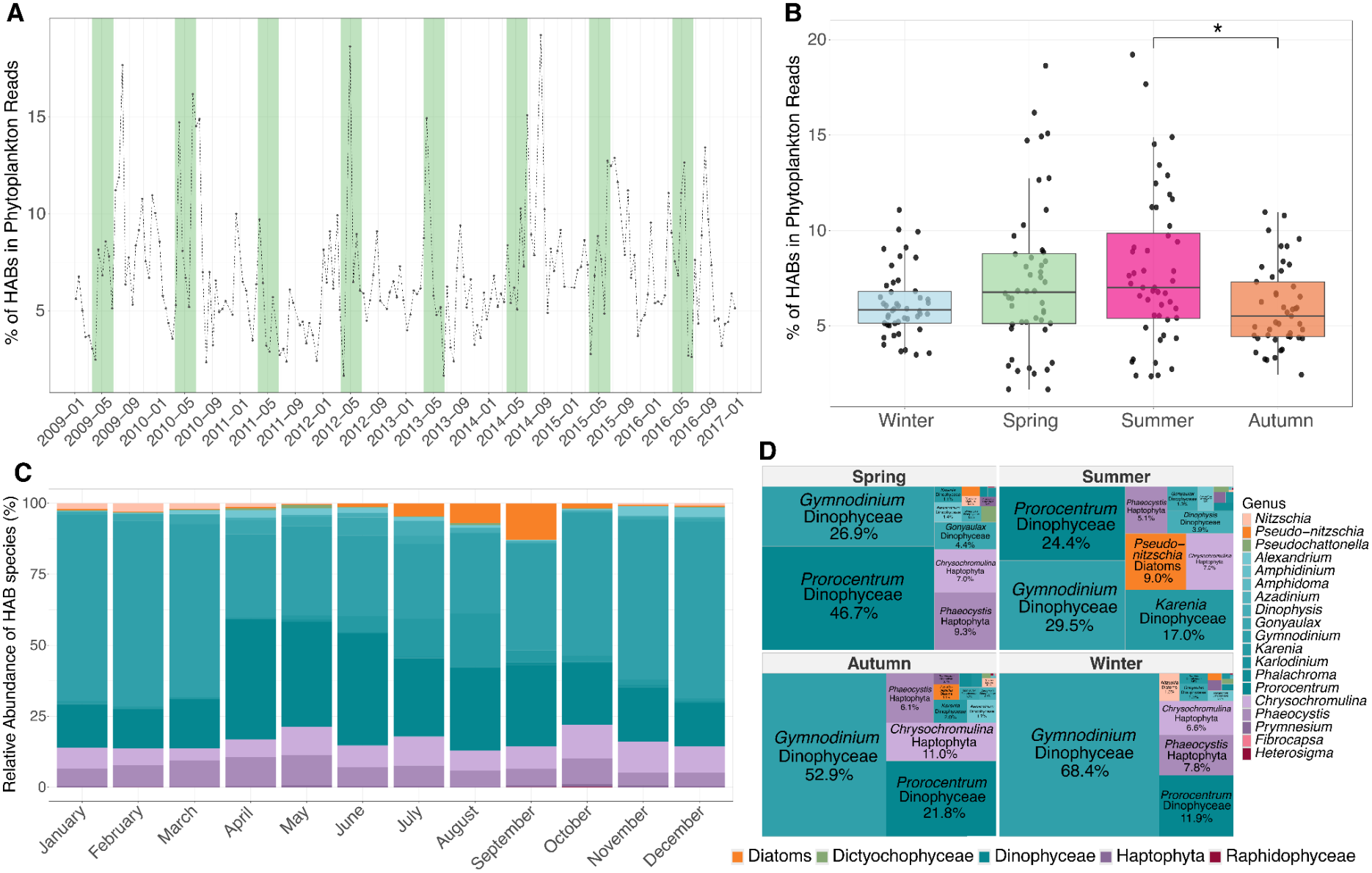
Seasonal dynamics and genus-level taxonomic composition of harmful algal bloom (HAB) taxa at SOMLIT-Astan (2009–2016). (**A**) Time series of HAB relative abundance, expressed as the percentage of phytoplankton reads assigned to HAB genera using 18S-V4 eDNA metabarcoding. Green shaded areas indicate the spring period. (**B**) Seasonal distribution of HAB relative abundance, with significant differences between seasons assessed using the Kruskal–Wallis test (*p* < 0.001), followed by Bonferroni-adjusted Dunn’s post hoc test. Significant pairwise differences are indicated above the boxplots. (**C**) Monthly relative abundance of HAB genera, illustrating seasonal changes in community composition. (**D**) Treemaps showing the relative contribution of HAB genera in each season, highlighting shifts in dominant taxa. The corresponding species-level analysis for SOMLIT-Astan is presented in Figure S2. Equivalent genus- and species-level analyses for the NEREA MareChiara time series, based on 18S-V9 eDNA metabarcoding, are provided in Figures S3 and S4, respectively. Complete HAB community treemaps and full time-series species composition plots for SOMLIT-Astan, NEREA MareChiara, and NEREA Sarno are provided in Figure S5 and Figure S6.

Fish community diversity derived from mitochondrial 12S eDNA metabarcoding at the EMO BON UiT observatory also varied across seasons (Figure 3). Shannon diversity was significantly lower in winter than in summer and autumn (Figure 3A), with higher monthly values generally observed in May, July–August, and November, and lower values in February, March, and December (Figure S7A). At the monthly scale, species richness exhibited considerable variability, particularly in February, May, August, and December, while relatively high and more consistent values were observed in March, July, and November (Figure S7B). These results indicate temporal variability in fish community diversity, with seasonal differences more pronounced for Shannon diversity than for species richness.

**Figure 3.**
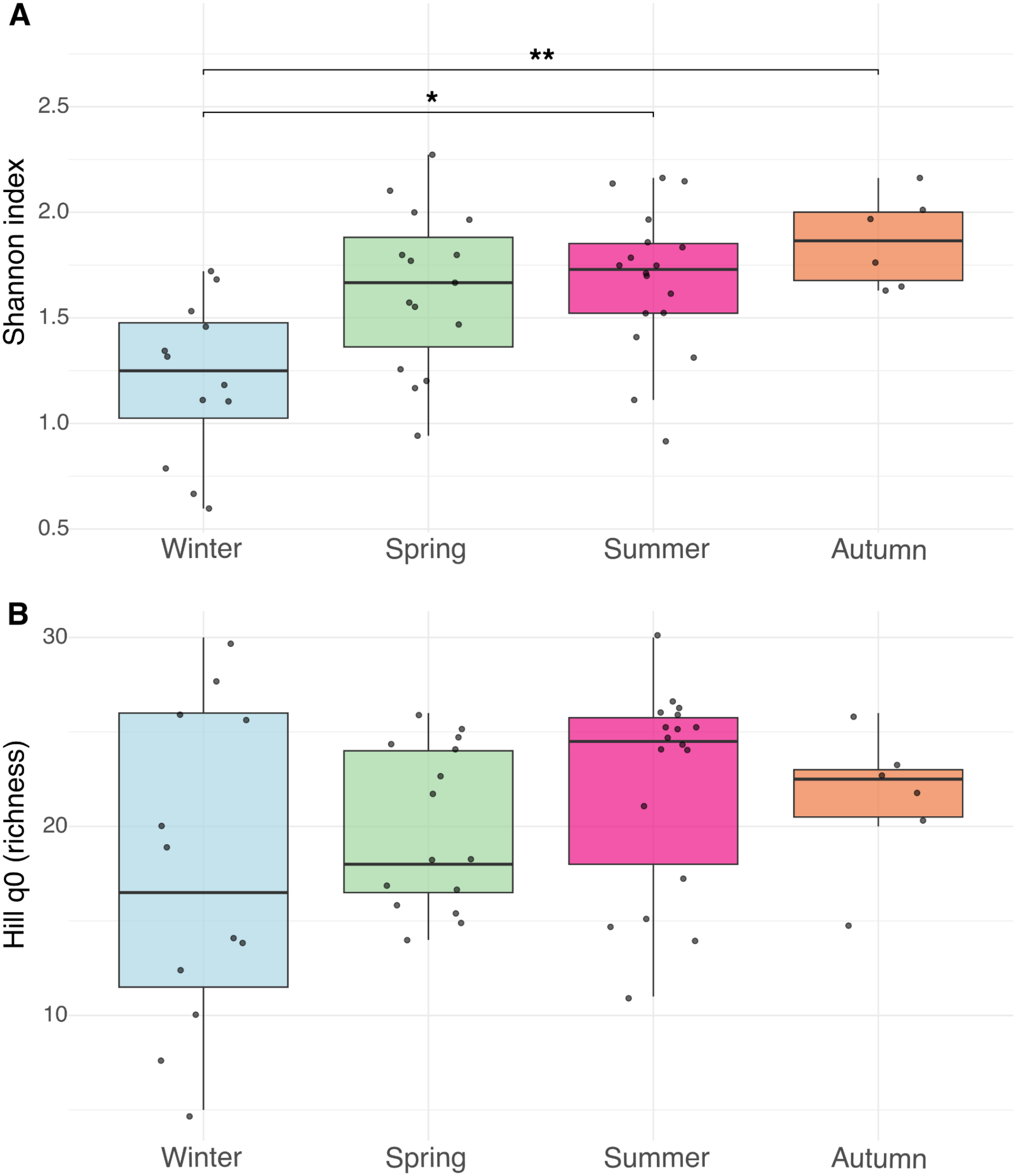
Seasonal patterns of fish diversity at the EMO BON UiT genomic observatory. Boxplots of (**A**) Shannon diversity index and (**B**) species richness by season, derived from mitochondrial 12S eDNA metabarcoding. Significant differences between seasons were assessed using the Kruskal–Wallis test (*p* < 0.001), followed by Bonferroni-adjusted Dunn’s test. These panels illustrate the Fish Species Composition EOV sub-variable and derived diversity indices.

Mitochondrial 16S rRNA metabarcoding along the Portuguese Atlantic coast detected five cetacean species during seasonal surveys conducted between 2021 and 2024: *Delphinus delphis* (common dolphin), *Grampus griseus* (Risso’s dolphin), *Tursiops truncatus* (common bottlenose dolphin), *Balaenoptera physalus* (fin whale), and *Phocoena phocoena* (harbour porpoise) (Figure 4). *Delphinus delphis* was frequently detected across sampling locations in both summer and winter, whereas the remaining species showed more heterogeneous spatial occurrences. The relative read composition of cetacean assemblages varied among sampling locations and seasons. Concurrent visual transect observations provided an additional record of cetacean occurrences for comparison with the eDNA detections.

**Figure 4.**
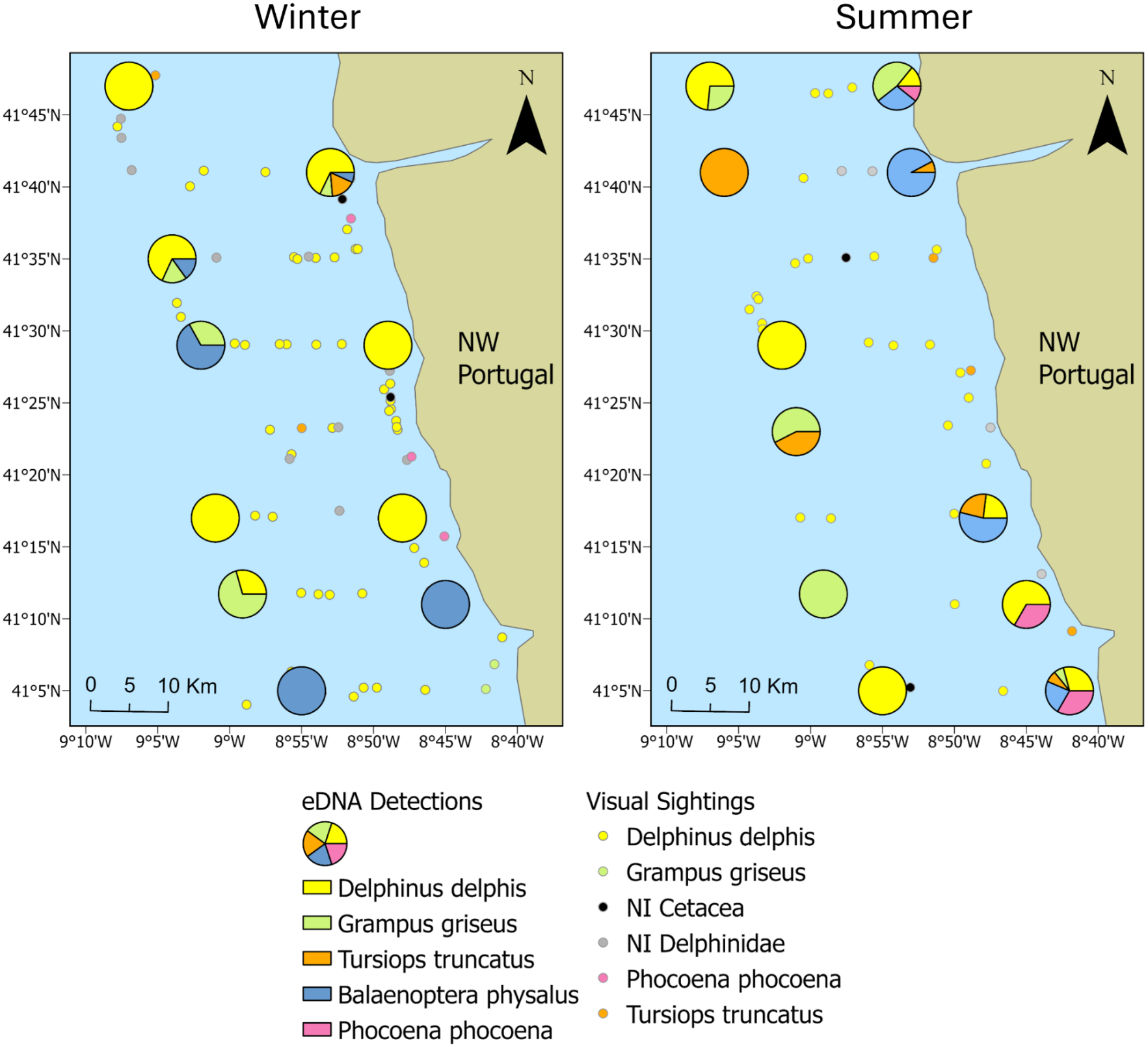
Cetacean detections from mitochondrial 16S rRNA eDNA metabarcoding along the Portuguese coast (summer and winter campaigns, 2021-2024). Pie charts show the relative read abundance and occurrence records for *Delphinus delphis, Grampus griseus, Tursiops truncatus, Balaenoptera physalus*, and *Phocoena phocoena*. Visual transect observations (dots) used for cross-validation are shown on the map. These presence/absence records form a “Marine Mammal Abundance and Distribution” EOV sub-variable and support EBV-level distribution products.

### 3.2 High-stake taxa of environmental, societal and conservation concerns

Beyond the baseline community patterns described above, eDNA metabarcoding revealed the occurrence and temporal variability of taxa of environmental and conservation concern, including potentially harmful algae, invasive alien species, and threatened marine vertebrates. At SOMLIT-Astan, potentially harmful algal taxa were repeatedly detected throughout the monitoring period, with considerable variation in their relative contributions to the phytoplankton assemblage (Figure 2; Figure S2). These detections included taxa assigned to genera associated with harmful algal blooms, such as *Alexandrium*, *Dinophysis*, *Karenia*, and *Pseudo-nitzschia*. Similarly, at NEREA, 18S-V9 metabarcoding revealed the occurrence of genera containing potentially harmful species, including *Karlodinium*, *Pseudo-nitzschia*, and *Gymnodinium* (Figures S3–S6).

Mitochondrial COI metabarcoding at the EMO BON UiT observatory detected three invasive alien species included in OSPAR monitoring lists: the skeleton shrimp *Caprella mutica* (Figure 5), the bryozoan *Schizoporella japonica*, and the clinging jellyfish *Gonionemus vertens* (Figure S8-S9). Comparison with occurrence records from GBIF and iNaturalist indicated that eDNA detections generally coincided with previously documented distribution ranges. At the ESC68N station, *C. mutica* was detected intermittently, with reads occurring in a limited number of samples (Figure 5D). A detection assigned to *S. japonica* was recorded north of the occurrence records retrieved from the reference databases. However, this detection was only supported by a small number of reads in a single sample, with no subsequent detections (Figure S8).

**Figure 5.**
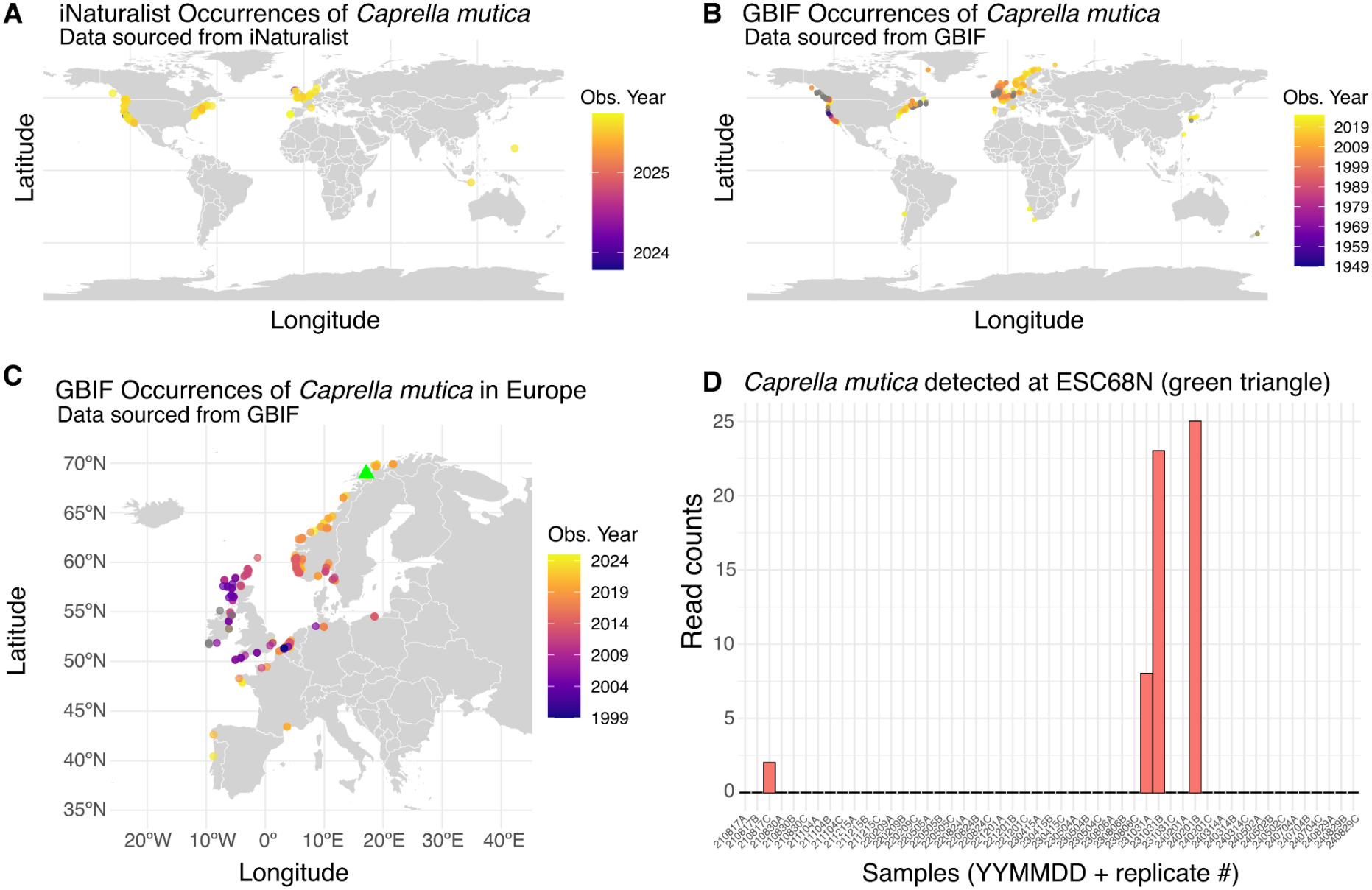
Detection of the invasive skeleton shrimp *Caprella mutica* at the EMO BON UiT genomic observatory (ESC68N, green triangle) via cytochrome oxidase unit I (COI) metabarcoding. Maps show known occurrences from (A) iNaturalist and (B, C) GBIF, with the green triangle in (C) indicating the ESC68N sampling station. Barplot (D) shows read counts of this OSPAR-listed invasive species in ESC68N samples over time.

Mitochondrial 12S metabarcoding at the same observatory also detected six fish taxa classified from Near Threatened to Endangered on the IUCN Red List (Figure 6): *Hippoglossus hippoglossus* (Atlantic halibut, Vulnerable), *Chimaera monstrosa* (rabbitfish, Near Threatened), *Coryphaenoides rupestris* (roundnose grenadier, Endangered), *Cyclopterus lumpus* (lumpfish, Near Threatened), *Somniosus microcephalus* (Greenland shark, Near Threatened), and *Reinhardtius hippoglossoides* (Greenland halibut, Near Threatened). Temporal detections and read counts varied considerably among taxa and sampling dates, with *C. lumpus*, *H. hippoglossus*, and *C. monstrosa* generally exhibiting higher read counts, while the remaining species were detected at lower read counts and less frequently (Figure 6). Comparison with GBIF records indicated broad agreement with the known geographic distributions of five of the six species (Figures S10–S14), whereas *C. rupestris* was detected north of the nearest mapped GBIF occurrences, with relatively low read counts restricted to a few samples (Figure S15).

**Figure 6.**
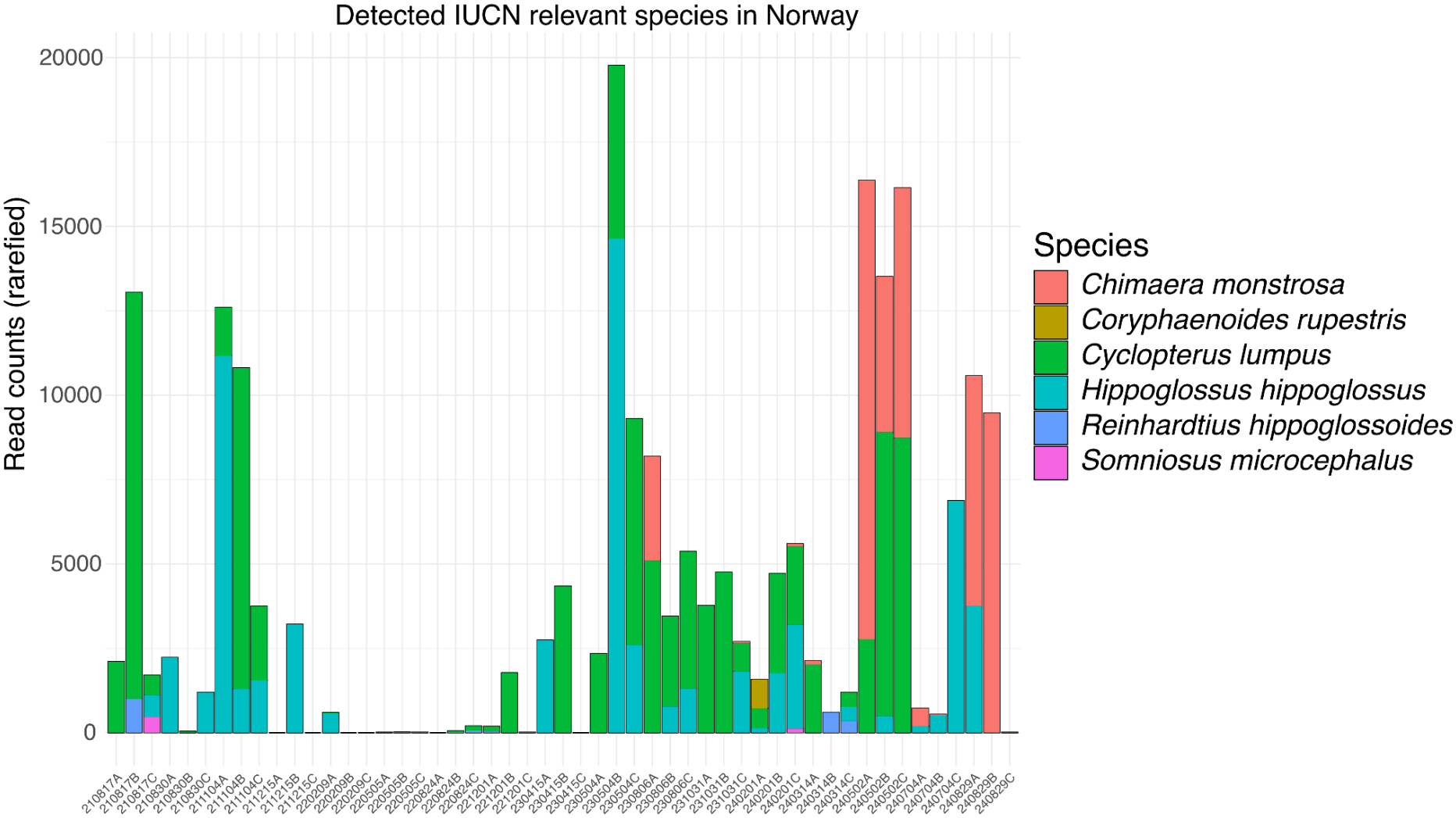
Temporal detections of IUCN Red List fish species from mitochondrial 12S eDNA metabarcoding at the EMO BON UiT observatory. Stacked barplots show occurrences of *Hippoglossus hippoglossus* (VU), *Chimaera monstrosa* (NT), *Coryphaenoides rupestris* (EN; tentative ID), *Cyclopterus lumpus* (NT), *Somniosus microcephalus* (NT), and *Reinhardtius hippoglossoides* (NT) across sampling dates (YYMMDD followed by biological replicate identifier).

Among the cetaceans detected along the Portuguese coast (Figure 4), *Balaenoptera physalus* is globally classified as Vulnerable (VU) on the IUCN Red List. At the national level, the Portuguese Red Book of Mammals (2023) classifies *Phocoena phocoena* as Critically Endangered (CR), *B. physalus* and *Grampus griseus* as Vulnerable (VU), *Delphinus delphis* as Near Threatened (NT), and *Tursiops truncatus* as Least Concern (LC). All five species are strictly protected under Annex IV of the EU Habitats Directive, while *T. truncatus* and *P. phocoena* are additionally listed under Annex II, highlighting their relevance to marine biodiversity monitoring and conservation assessments under the Marine Strategy Framework Directive (MSFD).

### 3.3 Target species abundance and biomass proxies

Targeted ddPCR measurements of *Engraulis encrasicolus* (European anchovy) at NEREA/LTER-MC revealed considerable temporal variation in eDNA concentrations between January 2020 and August 2021 (Figure 7). Target DNA concentrations fluctuated throughout the monitoring period, with several elevated measurements during summer and autumn and the highest observed value of approximately 1,210 copies L⁻¹ in July 2021 (Figure 7A). Seasonal distributions showed generally lower concentrations in winter and spring, whereas summer exhibited a broader range of values and autumn showed the highest median concentration (Figure 7B). These quantitative measurements provide a molecular proxy potentially informative of temporal variation in anchovy abundance or biomass.

**Figure 7.**
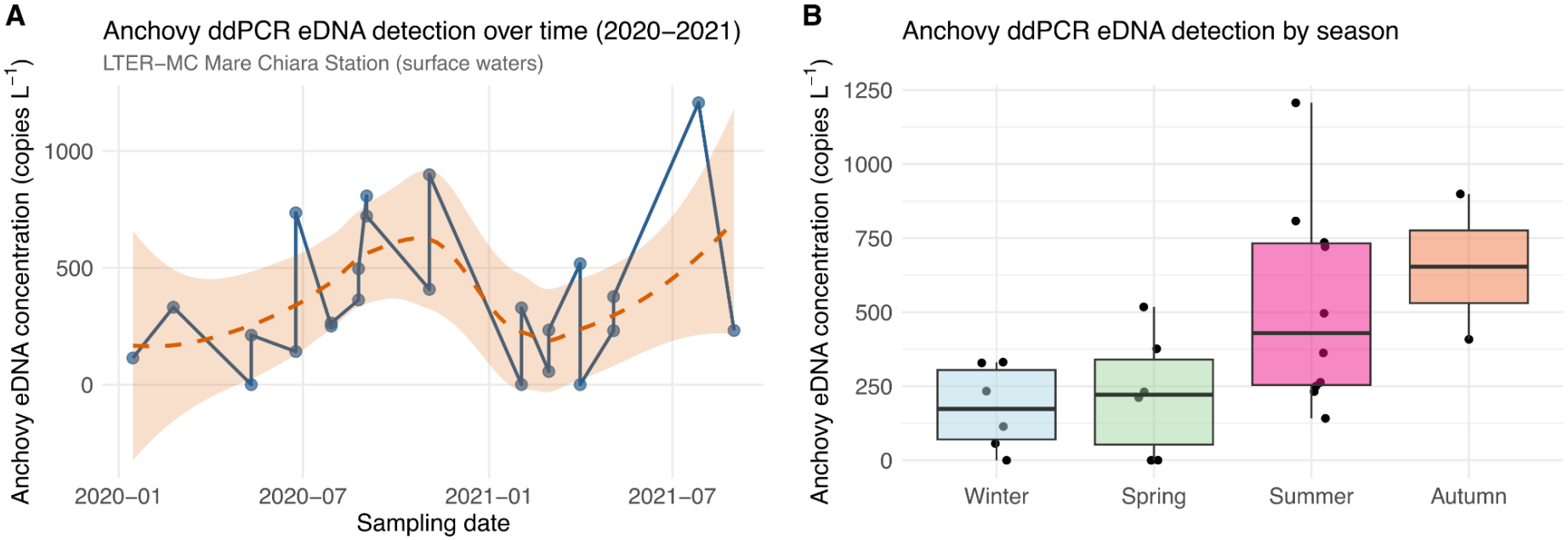
Temporal and seasonal variation in *Engraulis encrasicolus* (European anchovy) eDNA concentration at LTER-MC/NEREA, Mediterranean Sea (2020–2021). (A) Temporal variation in target DNA concentration, showing individual measurements (points) and mean concentrations per sampling date (line). (B) Seasonal distribution of target DNA concentrations, with points showing individual measurements. Concentrations are expressed as MT-CytB gene copies per litre of filtered seawater.

### 3.4 Integration into the EOV-EBV frameworks

The different eDNA approaches generated observational variables encompassing community composition and diversity, species occurrence records, and molecular abundance proxies. Their relationships with GOOS BioEco EOV categories, associated sub-variables, and candidate EBVs are summarized in Figure 8. The alluvial diagram illustrates the connections between molecular approaches, including 18S, 12S, COI, mitochondrial 16S metabarcoding, and targeted ddPCR, and EOV sub-variables such as phytoplankton composition, fish species composition and abundance, and marine mammal occurrences. These observational products were mapped to EBV classes related to Species populations, Community composition, and Ecosystem functioning, including species distribution, species abundances, ecosystem phenology, and ecosystem disturbances.

**Figure 8.**
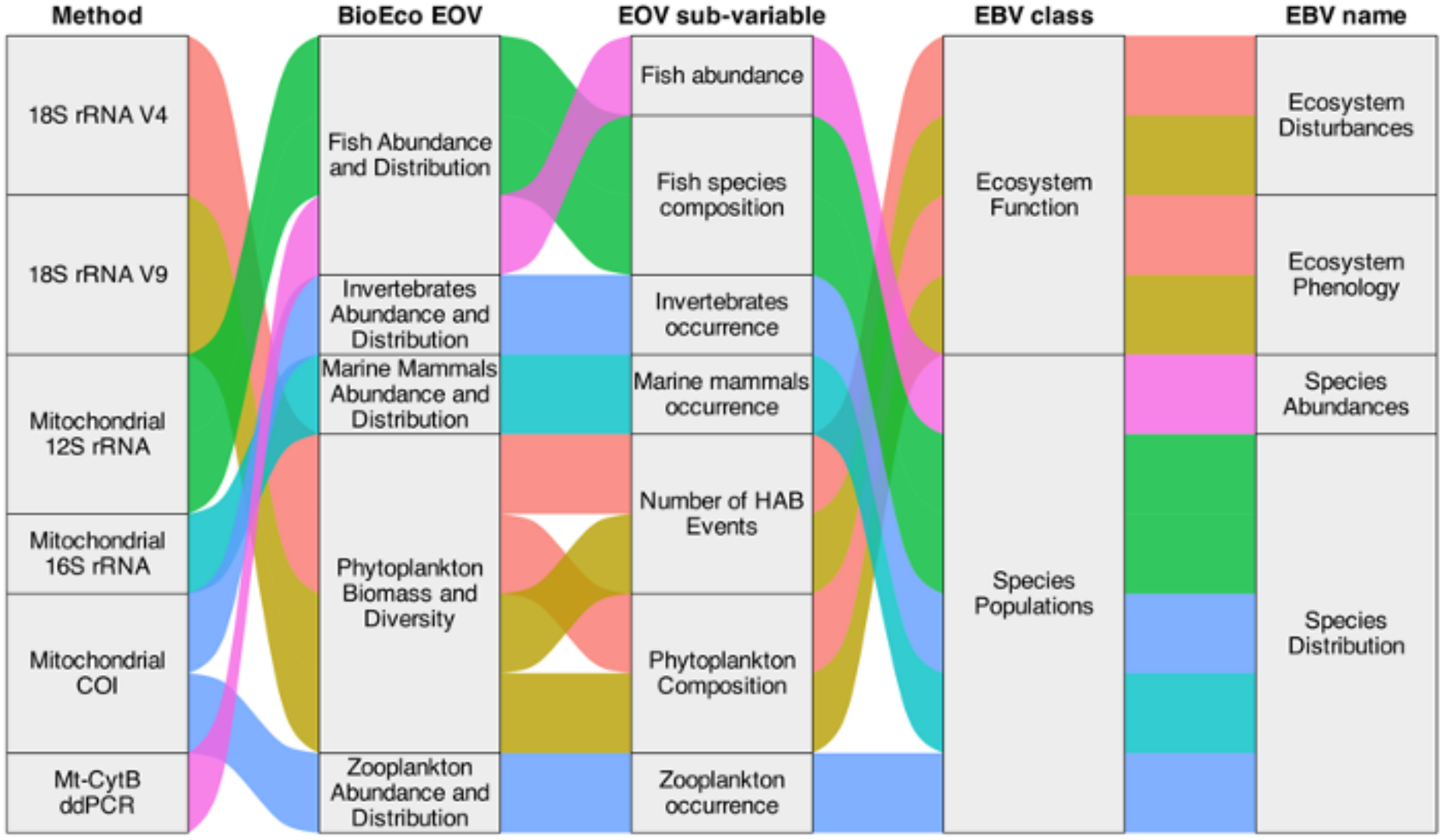
Conceptual relationships between eDNA data, derived BioEco EOVs, EOV sub-variables, and corresponding EBVs, based on the practical case studies presented in this work. The links to European biodiversity monitoring and policy frameworks are presented in Table S1.

## 4. Discussion

### 4.1 EOVs as operational products for marine eDNA monitoring

This study illustrates how existing marine eDNA datasets can be transformed into standardized observational products aligned with GOOS BioEco EOVs, providing a practical pathway towards their integration into sustained biodiversity monitoring programmes. Across four case studies encompassing multiple taxonomic groups and molecular approaches, the resulting variables captured community composition and diversity, temporal dynamics, species occurrences, and molecular abundance proxies (Figure 8). Rather than developing new sampling protocols or comprehensive biodiversity models, our approach focused on extracting ecologically meaningful information from existing molecular observations and organizing it according to established biodiversity data standards. In this context, EOV-aligned datasets represent an immediately achievable operational output, connecting molecular measurements with the information requirements of marine biodiversity monitoring.

The ecological patterns recovered from the case studies provide examples of the information that can be obtained from eDNA observations. At SOMLIT-Astan, seasonal changes in phytoplankton composition and the relative abundance of potentially harmful taxa were broadly consistent with patterns of seasonal phytoplankton succession previously documented at the same station using microscopy and molecular approaches (Guilloux et al. 2013; Caracciolo et al. 2022). Previous molecular studies at this station have also revealed finer-scale seasonal dynamics among nanoplanktonic diatoms (Arsenieff et al. 2020). At a broader regional scale, long-term observations at Plymouth L4 have documented pronounced seasonal phytoplankton dynamics in the Western English Channel (McEvoy et al. 2023), although local environmental differences may influence the timing and composition of seasonal blooms. Similarly, at NEREA, seasonal changes in phytoplankton composition and the relative abundance of potentially harmful taxa broadly reflected the recurrent phytoplankton succession documented by long-term observations in the Gulf of Naples (Ribera d’Alcalà et al. 2004; Zingone et al. 2019; Mordret et al. 2023).

Beyond phytoplankton, the temporal variability in fish diversity observed at the EMO BON UiT station illustrates the capacity of repeated eDNA sampling to characterize community dynamics, complementing studies demonstrating seasonal changes in coastal fish assemblages using metabarcoding (Sigsgaard et al. 2017, Jia et al. 2026). Recent large-scale monitoring initiatives, such as the All-Nippon Environmental DNA Monitoring Network (ANEMONE Global), further demonstrate that harmonized eDNA sampling and processing protocols can generate comparable biodiversity observations across geographically dispersed marine environments (Sioud et al. 2026).

eDNA-based observations can also complement conventional biodiversity monitoring approaches, providing additional information on species occurrence and distribution. In the CIIMAR cetacean dataset, concurrent visual surveys provided complementary occurrence information, illustrating the potential to integrate molecular and conventional approaches for monitoring highly mobile species. Recent comparisons of eDNA metabarcoding and cetacean visual surveys have demonstrated broadly similar detection patterns at regional scales while revealing differences at finer spatial resolutions (Álvarez-González et al. 2026). Together, these observations highlight the complementary nature of molecular and visual surveys and the potential value of integrating different observation methods into standardized biodiversity monitoring frameworks.

The operational value of this approach also depends on data standardization and accessibility. Harmonizing molecular observations and associated metadata using TDWG standards, particularly Darwin Core, facilitates their integration with existing biodiversity data infrastructures. Recent FAIR eDNA guidelines emphasize the importance of documenting the entire molecular workflow, including sampling procedures, marker selection, laboratory protocols, bioinformatic processing, taxonomic reference databases, and derived ecological measurements (Takahashi et al. 2025). Such information is essential for interpreting observations generated using different molecular approaches and for supporting their reuse across monitoring programmes.

The explicit recognition of DNA-based observations across the revised GOOS BioEco EOV specification sheets further supports the integration of molecular monitoring into the global ocean observing framework (GOOS 2026a–e). Our case studies illustrate how such observations can provide standardized information on species occurrence and community composition across multiple biological groups, while highlighting the need to distinguish molecular detections from quantitative estimates of organism abundance or biomass. The GOOS BioEco Metadata Portal and the associated IOC-OBIS metadata tools provide an additional connection between these datasets and the international network of marine biodiversity observing programmes. Publication of standardized DNA-derived occurrence records through OBIS could further strengthen their discoverability and interoperability beyond deposition in general-purpose repositories.

Although conceptually related, EOVs and EBVs serve complementary purposes. EOVs coordinate the observation of essential components of ocean ecosystems, whereas EBVs provide a framework for integrating biodiversity information across spatial and temporal scales to characterize changes in biodiversity state (Jetz et al. 2019). The standardized eDNA-derived observations presented here can therefore contribute to EBV development, particularly within the ‘Species populations’ and ‘Community composition’ classes, with additional potential contributions to Ecosystem functioning. For example, fish and marine mammal occurrence records can inform species distribution products; phytoplankton and fish community observations can contribute to taxonomic diversity assessments; and repeated phytoplankton observations may provide information relevant to ecosystem phenology. Targeted quantitative assays may also provide inputs for species abundance assessments. However, developing comprehensive EBV products generally requires further integration of observations, adequate spatial and temporal coverage, and, where appropriate, modelling and uncertainty assessment.

Our results therefore illustrate how eDNA-derived EOV sub-variables can provide building blocks for EBVs, rather than representing fully operational EBV products.

### 4.2 Accuracy, limitations, and operational challenges of eDNA-based monitoring

Despite their potential for marine biodiversity monitoring, the ecological interpretation of eDNA-derived variables remains subject to methodological uncertainties that depend on the molecular approach, target taxa, and environmental context. A central limitation concerns the relationship between metabarcoding read counts and organism abundance or biomass. Differences in primer affinity, PCR amplification efficiency, gene copy number, DNA extraction efficiency, and sequencing depth can affect the representation of taxa in metabarcoding datasets, meaning that uncalibrated relative read abundances do not necessarily correspond to relative organism abundances (Kelly et al. 2019; Shelton et al. 2023). Nevertheless, quantitative molecular approaches offer opportunities to overcome some of these limitations, particularly for microbial plankton. For marine protists, mock communities of known cell composition can help assess and calibrate taxon-specific biases, although constructing representative communities remains challenging (Catlett et al. 2020; Marinchel et al. 2023). For marine prokaryotes, the integration of internal standards or flow cytometry measurements with metabarcoding has enabled estimates of absolute marker-gene abundances and, with appropriate validation, cell abundances (Lin et al. 2019; Jones-Kellett et al. 2024; Williams et al. 2026). Quantitative shotgun metagenomics using synthetic DNA spike-ins (Zaramela et al. 2022), or combining genomic internal standards with predominantly single-copy marker genes, such as *recA* for bacteria and *psbO* for both prokaryotic and eukaryotic phytoplankton, can also provide taxonomically resolved estimates of absolute microbial abundance (Pierella Karlusich et al. 2023, Bei et al. 2026). The use of these marker genes reduces biases associated with variation in ribosomal RNA gene copy number, although uncertainties related to DNA recovery, genome ploidy, and taxon-specific biases remain. These limitations are particularly relevant for 18S rRNA metabarcoding of diverse eukaryotic communities, where gene copy numbers can vary substantially among taxa. Accordingly, the relative abundance of potentially harmful algal taxa reported in the SOMLIT-Astan and NEREA case studies should be interpreted as the proportion of phytoplankton sequencing reads assigned to these taxa, rather than a direct measurement of their cell abundance or biomass.

For multicellular organisms, quantitative interpretation faces additional challenges because the DNA recovered from environmental samples does not necessarily reflect the abundance or biomass of the organisms from which it originates. For fish, calibration using mock DNA communities and statistical models accounting for species-specific PCR amplification efficiencies has improved estimates of relative DNA contributions from metabarcoding data (Shelton et al. 2023). Moreover, integrating metabarcoding with morphological observations through statistical calibration has enabled species-specific estimates of larval fish abundance in collected ichthyoplankton samples (Gold et al. 2024). In environmental water samples, however, translating DNA concentrations into organism abundance requires accounting for variability in DNA shedding, transport, and degradation. Despite these challenges, targeted quantitative eDNA surveys have produced spatial indices of Pacific hake abundance broadly consistent with conventional acoustic-trawl estimates, demonstrating the potential for quantitative applications when appropriately validated (Shelton et al. 2022). These considerations also apply to marine mammals, for which the relationship between eDNA concentrations and population abundance remains uncertain. Thus, the relative read contributions of cetacean species detected along the Portuguese coast should be interpreted as differences in the representation of their DNA in the samples, rather than as estimates of their relative population sizes.

Targeted quantitative approaches, including qPCR and ddPCR, provide a complementary means of estimating species-specific eDNA concentrations. Their potential to inform organism abundance and biomass has been demonstrated in numerous aquatic studies, although the strength of these relationships varies among species and environmental conditions. A review by Rourke et al. (2022) found positive relationships between eDNA concentrations and fish abundance or biomass in most of the studies examined, supporting the application of quantitative eDNA measurements as complementary fisheries monitoring tools. More recently, Claver et al. (2026) demonstrated the potential of integrating quantitative eDNA measurements with acoustic-trawl data to estimate European anchovy biomass, highlighting the relevance of molecular observations for fish stock assessments. In our study, ddPCR measurements of *E. encrasicolus* at NEREA/LTER-MC revealed considerable temporal variation in target DNA concentrations, with generally higher concentrations observed during summer and autumn. The mean concentration across positive detections (425 copies L⁻¹) was comparable to that reported (470 copies L⁻¹) for the same species in the Bay of Biscay using digital PCR targeting the mitochondrial *cytB* gene (Claver et al. 2026). Moreover, the concentrations observed were within the same order of magnitude as those reported for other pelagic fish species, such as Atlantic mackerel and Atlantic herring, using ddPCR assays targeting the same mitochondrial gene (Hestetun et al. 2023). The temporal patterns observed are consistent with the seasonal ecology of European anchovy in the Mediterranean, where reproductive activity generally peaks during summer (Basilone et al. 2020). Acoustic surveys have also documented substantial anchovy biomass in the Gulf of Naples and surrounding Tyrrhenian coastal waters, with spatial distributions influenced by coastal morphology, riverine inputs, and environmental conditions (Bonanno et al. 2016; Catanese et al. 2017). Nevertheless, eDNA concentrations can also be influenced by DNA shedding rates, organism physiology, water temperature, degradation, and hydrodynamic transport (Strickler et al. 2014; Sassoubre et al. 2016; Hansen et al. 2018). Without direct calibration against independent biomass or abundance estimates, the observed DNA copy concentrations should therefore be considered molecular proxies for fish abundance rather than absolute estimates of fish biomass.

Taxonomic assignment represents another important source of uncertainty, particularly when short metabarcoding markers do not provide sufficient resolution to distinguish closely related species. This limitation is especially relevant to the 18S-V4 and 18S-V9 analyses of potentially harmful algae, where species boundaries can be difficult to resolve and species-level assignments may be less reliable than genus-level identifications (Gaonkar and Campbell 2023). The considerably shorter length of the 18S-V9 region compared with V4 may further constrain species-level discrimination, although their relative taxonomic resolution varies among phytoplankton groups (Choi and Park 2020; Stuart et al. 2024). For example, Gaonkar and Campbell (2023) reported better resolution of *Pseudo-nitzschia* and *Phaeocystis* with V4, whereas V8–V9 distinguished certain species within *Karenia*, *Karlodinium*, and *Prorocentrum* that V4 could not. To address these uncertainties, we prioritised genus-level analyses, including all ASVs assigned to genera containing at least one potentially harmful species, while retaining complementary species-level assessments (Figures 2, S2–S4). This approach reduces reliance on potentially uncertain species-level assignments and provides broader coverage of potentially HAB-associated assemblages, but may also include non-harmful species within these genera. Conversely, species-level assessments offer greater taxonomic specificity when assignments are reliable, but may exclude sequences that cannot be confidently resolved to species. Moreover, the molecular detection of potentially harmful taxa does not necessarily indicate the presence of toxic strains or an ongoing HAB, as toxin production can vary among species, strains, and environmental conditions (Cembella et al. 2023).

Nevertheless, our genus- and species-level analyses captured temporal variation in potentially harmful taxa, including seasonal patterns at SOMLIT-Astan, highlighting the potential value of eDNA time-series observations for HAB surveillance. Provided that sampling protocols, laboratory procedures, and bioinformatic pipelines remain standardized over time, such observations could help establish comparable baselines and identify periods of increased occurrence or shifts in potentially harmful assemblages requiring targeted monitoring (Ríos-Castro et al. 2023). Targeted molecular approaches, such as ddPCR and loop-mediated isothermal amplification (LAMP), could complement metabarcoding-based surveillance through more specific detection and, where applicable, quantification of selected HAB taxa (Lee et al. 2020; Fujiyoshi et al. 2021). However, translating eDNA-based observations into reliable early-warning indicators or the GOOS EOV sub-variable *Number of HAB Events* would require additional validation and explicit criteria defining bloom occurrence, potentially integrating cell abundance, biomass, toxin measurements, or other independently established thresholds (John et al. 2026).

Detection uncertainty also affects the interpretation of occurrence and distribution records. The isolated, low-read detection of *S. japonica* north of its previously documented occurrence records along the Norwegian coast (Husa et al. 2023) illustrates the difficulty of distinguishing rare or newly established populations from transient eDNA, contamination, or taxonomic misassignment (Couton et al. 2022). The EMO BON UiT fish observations further highlight the importance of considering species ecology and sampling depth when interpreting molecular detections. Although water samples were collected at approximately 2 m depth, several detected species are typically associated with deeper habitats. While *Cyclopterus lumpus* and *Hippoglossus hippoglossus* are expected in the region, the detections of *Chimaera monstrosa*, *Coryphaenoides rupestris*, *Reinhardtius hippoglossoides*, and *Somniosus microcephalus* require additional ecological context. For example, *C. monstrosa* is known to undertake seasonal inshore migrations into shallower waters at northern latitudes, potentially consistent with its detections in May and August, although these movements do not necessarily extend to the sampled surface layer (Froese and Pauly 2026). Similarly, the February detection of *C. rupestris* coincides with its reported spawning season, and pelagic early life stages have been documented, although predominantly at greater depths (Bergstad and Gordon 1994). Furthermore, despite a 100% sequence match to *C. rupestris*, the absence of reference barcodes for some related grenadier species limits confidence in the species-level assignment, illustrating how incomplete reference libraries can complicate the interpretation of unexpected detections (Weigand et al. 2019; Keck et al. 2023). More generally, eDNA transport, species life-history characteristics, and potential inputs associated with fishing activities may contribute to unexpected detections. Such records should therefore be interpreted cautiously and should not be considered definitive evidence of species occupancy at the sampled depth or range expansion without further validation (Goldberg et al. 2016; Couton et al. 2022). Confidence-scoring approaches could further support the evaluation of uncertain species-level eDNA detections before their integration into biodiversity monitoring and assessment frameworks (Polanco F. et al. 2025).

Beyond analytical performance, operational implementation requires consideration of costs, technical expertise, and infrastructure. Although eDNA approaches can reduce field effort and enable the simultaneous detection of multiple taxa, their overall costs depend on sampling design and frequency, filtration and preservation, DNA extraction, amplification, sequencing, quality control, bioinformatic processing, and data management (Elbrecht et al. 2017; Hirsch et al. 2026). Routine implementation requires specialized expertise in molecular biology, bioinformatics, taxonomy, and ecological interpretation, although DNA extraction, sequencing, and bioinformatic analyses can be outsourced to commercial providers or shared facilities, reducing the need for dedicated molecular laboratory infrastructure (Hirsch et al. 2026). Nevertheless, reliable long-term monitoring requires rigorous application of standardized operating procedures (SOPs) covering sample collection, filtration and preservation, laboratory processing, quality assurance, and bioinformatic analyses to ensure consistency across monitoring programmes, laboratories, and time (De Brauwer et al. 2023; Oladi et al. 2024; Hirsch et al. 2026). Automated eDNA samplers, which can standardize water collection and filtration and, in some systems, sample preservation, offer additional opportunities to improve sampling consistency and temporal coverage, although their performance must be validated for the intended monitoring conditions (Formel et al. 2021). Differences in institutional capacities and implementation of these procedures may otherwise compromise the comparability and continuity of molecular observing programmes, highlighting the importance of harmonized protocols, quality-assurance schemes, and accessible analytical workflows.

The environmental footprint of molecular monitoring should also be considered when evaluating its operational scalability. Water filtration, DNA extraction, PCR amplification, and sequencing workflows rely on disposable plastic consumables, reagents, laboratory equipment, and energy-intensive infrastructure, generating material waste and associated environmental impacts (Ragazzi et al. 2023). Laboratory sustainability assessments have highlighted the contribution of single-use plastics to the environmental footprint of biological research and demonstrated potential benefits of reducing or reusing certain consumables (Ragazzi et al. 2023; Mansouri et al. 2026). Future eDNA monitoring programmes should therefore consider strategies to reduce unnecessary consumable use and optimize processing workflows, while maintaining the contamination controls required for reliable molecular detection (Goldberg et al. 2016). Reusing existing samples and integrating eDNA analyses into established ocean observing programmes may also improve resource efficiency. Furthermore, reanalysing existing sequencing datasets for taxonomic groups beyond those originally investigated can maximize the biodiversity information obtained from a single sampling and sequencing effort, provided that the markers used offer appropriate taxonomic coverage and resolution. Preserving raw sequencing data alongside sufficiently detailed, standardized sample and methodological metadata is therefore essential to facilitate their broader reuse and future reanalysis. Ultimately, evaluating the cost-effectiveness and sustainability of eDNA monitoring will require comparisons that account for analytical performance, biodiversity coverage, financial costs, and environmental impacts across the complete monitoring workflow.

### 4.3 Policy relevance and integration into marine biodiversity monitoring

The standardized variables generated in this study have potential applications across several European and regional biodiversity monitoring frameworks. However, translating eDNA-based observational products into operational policy indicators requires alignment with the specific ecological attributes, assessment criteria, reference conditions, and thresholds defined by each framework. The case studies therefore demonstrate how eDNA observations can contribute relevant information, while highlighting where additional methodological development or validation would be needed before their use in formal environmental assessments.

#### Water Framework Directive (WFD)

Phytoplankton composition and abundance are biological quality elements used to assess ecological status in coastal and transitional waters (EEA 2018). The SOMLIT-Astan and NEREA datasets illustrate how 18S metabarcoding can contribute standardized information on phytoplankton community composition, seasonal dynamics, and the occurrence of potentially harmful taxa. Previous molecular studies in both regions have demonstrated the potential of metabarcoding to resolve finer-scale taxonomic and seasonal dynamics, particularly among nanoplanktonic diatoms and dinoflagellates (Arsenieff et al. 2020; Mordret et al. 2023). These molecular observations could complement established microscopy, pigment, and environmental monitoring approaches, particularly by improving the characterization of taxonomic composition and potentially harmful taxa. However, integrating them into WFD assessments would require compatibility with existing phytoplankton assessment methods and, where relevant, calibrated relationships with cell abundance, biomass, and established ecological status boundaries. Molecular detections of potentially harmful species could also inform targeted surveillance, but should not be equated with confirmed harmful bloom events.

#### Marine Strategy Framework Directive (MSFD)

The eDNA-derived variables presented here relate to several descriptors of Good Environmental Status (Danovaro et al. 2016). Descriptor D1 (Biodiversity) encompasses the distribution and abundance of marine species and the condition of pelagic habitats, to which fish, marine mammal, and phytoplankton observations can contribute. Descriptor D2 (Non-indigenous species) is particularly relevant to the detection of invasive taxa at the EMO BON UiT observatory, including records that may warrant further investigation in areas with limited conventional monitoring. Quantitative anchovy eDNA measurements could provide complementary information relevant to D3 (Commercial fish and shellfish), while community composition, diversity, and abundance-related variables may also inform D4 (Food webs). Finally, phytoplankton community dynamics and the occurrence of potentially harmful taxa are relevant to D5 (Eutrophication), although assessments of eutrophication require additional environmental measurements and established assessment criteria. The integration of standardized molecular observations across these descriptors could broaden the biodiversity information available to coordinated monitoring programmes, provided that the derived indicators are validated for their intended assessment purposes.

#### EU Habitats Directive

The CIIMAR cetacean case study is directly relevant to the monitoring of protected marine mammals. All five detected species are included under Annex IV of the Habitats Directive, while *T. truncatus* and *P. phocoena* are additionally listed under Annex II, requiring the designation of Special Areas of Conservation (European Council 1992). The resulting eDNA occurrence records can complement visual surveys and contribute information on the spatial and seasonal presence of protected species, including those that may be difficult to observe consistently. Repeated molecular observations could also help identify areas or periods warranting more intensive monitoring. Nevertheless, species detections alone are insufficient to assess population abundance, conservation status, or habitat suitability, and their contribution to Natura 2000 assessments would depend on integration with existing ecological and population-level information.

#### Regional sea conventions

The invasive alien species detected at the EMO BON UiT observatory are relevant to OSPAR monitoring priorities in the Northeast Atlantic, including its indicator addressing trends in new records of non-indigenous species (Stæhr et al. 2022). In particular, the detection of *C. mutica* at the northern Norwegian observatory can be placed in the context of its rapid expansion across European coastal waters since its first recorded introduction in the Netherlands in 1994. Historical surveys documented its spread along the Norwegian coast and highlighted shipping, aquaculture, and artificial coastal structures as important pathways of dispersal (Cook et al. 2007). More recent assessments confirm the occurrence of *C. mutica* along the Norwegian coast as far north as Tromsø and classify the species as presenting a very high ecological risk in Norway (Mortensen et al. 2023). Repeated eDNA sampling could complement existing distribution records and help identify emerging occurrences requiring further investigation. In the Mediterranean, the NEREA anchovy ddPCR observations are relevant to the broader fisheries and biodiversity monitoring objectives of the UNEP Mediterranean Action Plan (UNEP-MAP), whose Integrated Monitoring and Assessment Programme includes indicators of commercially exploited fish stocks (UNEP/MAP 2016). While quantitative eDNA concentrations cannot directly replace conventional spawning-stock biomass estimates, they may provide complementary information on local occurrence and temporal variability following appropriate calibration. The phytoplankton analyses also demonstrate approaches potentially transferable to other regional frameworks, such as HELCOM in the Baltic Sea, where seasonal phytoplankton succession and the relative biomass of diatoms and dinoflagellates are addressed through dedicated ecosystem indicators (HELCOM 2023a, b). Their application to these regional indicators would nevertheless require adaptation to the relevant geographic, ecological, and regulatory contexts.

#### IUCN Red List and conservation assessments

The detection of fish taxa of conservation concern at the EMO BON UiT observatory, together with cetacean species along the Portuguese coast, illustrates the capacity of eDNA metabarcoding to provide occurrence information relevant to conservation assessments, including for taxa that may be challenging to detect using conventional surveys. Importantly, conservation status may differ across geographic scales, highlighting the relevance of regional and national assessments alongside global IUCN Red List classifications. As illustrated by the Portuguese cetacean case study, several detected species are of national conservation concern, particularly *P. phocoena*, which is classified as Critically Endangered in mainland Portugal. Standardized, georeferenced eDNA records can complement existing biodiversity databases such as OBIS and GBIF and potentially improve knowledge of species distributions in under-sampled regions. Such information may contribute to future conservation assessments at global, regional, and national scales, particularly when incorporated into sustained monitoring networks capable of documenting changes in species occurrence and distribution over time (IUCN Standards and Petitions Committee 2024). However, isolated detections cannot establish population trends or changes in extinction risk, and unexpected records require careful taxonomic verification before being used in species range assessments.

Overall, the integration of eDNA observations into biodiversity monitoring depends on the development of transparent pathways connecting molecular measurements, standardized EOV products, ecological interpretation, and policy-specific indicators. The four case studies demonstrate that a range of biodiversity variables can already be extracted from existing eDNA datasets and organized within internationally recognized frameworks. Further progress will depend on harmonized protocols, sustained observational coverage, expanded and curated taxonomic reference libraries, improved quantitative interpretation, accessible data infrastructures, and collaboration between molecular ecologists, observing networks, and the institutions responsible for environmental assessment and conservation policy.

## 5. Conclusions

The four case studies demonstrate how existing marine eDNA observations can be transformed into standardized products aligned with GOOS BioEco EOVs, encompassing diverse taxonomic groups, ecological attributes, and species of environmental and conservation concern. By organizing these observations using Darwin Core standards and making the resulting datasets publicly accessible, this study provides a practical proof of concept for translating molecular biodiversity data into interoperable EOV products that can serve as building blocks for EBVs and policy-relevant indicators. Importantly, this approach provides a foundation for extending similar efforts to larger existing biomolecular datasets, including those generated by regional surveys and global oceanographic expeditions, thereby maximizing their value for marine biodiversity monitoring. The potential applications of these products across European and regional monitoring frameworks, including the MSFD, WFD, Habitats Directive, OSPAR, and UNEP-MAP, as well as IUCN conservation assessments, highlight the broader relevance of integrating molecular biodiversity information into established environmental assessment processes.

The integration of eDNA alongside conventional approaches within existing marine observing programmes offers a promising pathway towards more comprehensive and coordinated biodiversity monitoring. Sustained observations, harmonized protocols, expanded taxonomic reference libraries, accessible data infrastructures, and further development of quantitative and analytical approaches will be essential to support the transition from standardized EOV products to operational EBVs and policy-relevant indicators.

## Data availability

The eDNA-based BioEco EOV datasets generated in this study, together with their associated metadata, are deposited in Zenodo as Frictionless Data Packages, with column names following Darwin Core terms (https://doi.org/10.5281/zenodo.25240355; Junger et al. 2026). The observing programmes underlying these datasets are also registered in the GOOS BioEco EOV Metadata Portal (https://bioeco.goosocean.org/).

Raw metabarcoding sequencing data are available through the European Nucleotide Archive (ENA) under the following BioProject accessions: SOMLIT-Astan 18S-V4 (PRJEB48571), NEREA 18S-V9 (PRJEB98195; PRJNA1023387), EMO BON UiT 12S and COI (PRJEB98105), and CIIMAR cetacean 16S (PRJEB113269).

Additional processed datasets, sample metadata, and experimental protocols are publicly available in Zenodo. The SOMLIT-Astan 18S-V4 ASV table is available at https://doi.org/10.17882/107693 (Henry et al. 2025), and the NEREA 18S-V9 sample metadata at https://doi.org/10.5281/zenodo.17669960 (D’Alelio et al. 2026). The NEREA ddPCR measurements and associated metadata are available at https://doi.org/10.5281/zenodo.20802289 (Eliso et al. 2026b), together with the corresponding protocol at https://doi.org/10.5281/zenodo.17670154 (Eliso et al. 2026a).

The scripts used for phytoplankton taxonomic filtering and identification of potentially harmful algal taxa are publicly available at https://github.com/pcjunger/phyto-tax-pr2 and https://github.com/pcjunger/eDNA-EOVs-HABs, respectively. An overview of the datasets, reference databases, and bioinformatic pipelines evaluated within MARCO-BOLO is available at https://doi.org/10.5281/zenodo.20766608 (Jensen et al. 2026).

## Author Contributions

**Conceptualization:** PCJ. **Data Curation:** PCJ, MRJ, JLB, LA, GV, LK, DB, MCE, AMC. **Formal Analysis:** PCJ, MRJ, JLB, LA, LK, DB, MCE, AMC. **Visualization:** PCJ, MRJ, JLB, LA, LK, DB, MCE, AMC. **Project Coordination:** NP, DKM, CB. **Funding Acquisition:** FN, DD, RC, KP, NP, LZ, CB, ISP, CM. **Writing – Original Draft:** PCJ. **Writing – Review & Editing:** All authors.

## Acknowledgements

We thank MARCO-BOLO WP1 team for guidance on biodiversity data standards. We acknowledge the teams who conducted fieldwork, laboratory, and data processing to generate the high-quality eDNA data used in this study: SOMLIT-Astan (Station Biologique de Roscoff, France), NEREA (Stazione Zoologica Anton Dohrn, Naples, Italy), EMO BON UiT, and CIIMAR. We also thank participants of the Biodiversa+ Conference (Barcelona, May 2025), the 3rd MARCO-BOLO co-design workshop (Figueroa Ashforth et al. 2025; https://zenodo.org/records/17244832), and the cross-realm eDNA workshop during BioMonWeek2026 (Montpellier, May 2026) for insightful discussions on eDNA-based essential variables.

