## Supplementary Tables for "From eDNA Observations to Essential Variables and Policy-Relevant Indicators for Marine Biodiversity Monitoring"

**Supplementary Table S1.** Marine eDNA-derived observations from the four case studies, their correspondence with GOOS BioEco Essential Ocean Variables (EOVs) and specification sheets, and potential links to Essential Biodiversity Variables (EBVs) and EuropaBON biodiversity data products. eDNA, environmental DNA; COI, cytochrome c oxidase subunit I; ddPCR, droplet digital PCR; HAB, harmful algal bloom; IAS, invasive alien species; mt-CytB, mitochondrial cytochrome b.

| Case study | Site | Description | Genetic marker | GOOS BioEco EOV | EOV sub-variable | GOOS specification sheet | Candidate EBV class | Candidate EBV name | EuropaBON EBV |
|---|---|---|---|---|---|---|---|---|---|
| **Phytoplankton seasonal dynamics** | SOMLIT-Astan (Roscoff) | Seasonal patterns of phytoplankton taxonomic composition and relative read abundance | 18S rRNA V4 | Phytoplankton Biomass and Diversity | Phytoplankton Community Composition | GOOS 2026a | Ecosystem function | Ecosystem phenology | Phenology of marine spring phytoplankton bloom |
| **Potentially harmful algal taxa** | SOMLIT-Astan (Roscoff) | Detection of harmful algal bloom (HAB) taxa over seasonal cycles | 18S rRNA V4 | Phytoplankton Biomass and Diversity | Phytoplankton Community Composition; Number and Composition of HAB Events | GOOS 2026a | Ecosystem function | Ecosystem disturbances | Marine HABs |
| **Potentially harmful algal taxa** | NEREA / LTER-MC & Sarno (Mediterranean) | Detection of harmful algal bloom (HAB) taxa over seasonal cycles | 18S rRNA V9 | Phytoplankton Biomass and Diversity | Phytoplankton Community Composition; Number and composition of HAB Events | GOOS 2026a | Ecosystem function | Ecosystem disturbances | Marine HABs |
| **Fish community composition** | EMO BON UiT (Norway) | Seasonal patterns of marine fish diversity | Mitochondrial 12S rRNA | Fish Abundance and Distribution | Taxonomic Identity; diversity indices as derived products | GOOS 2026b | Species populations / Community composition | Species distribution / Community taxonomic diversity | Species distributions of marine fishes |
| **Fish species of conservation concern** | EMO BON UiT (Norway) | Occurrence records of fish classified under the IUCN Red List | Mitochondrial 12S rRNA | Fish Abundance and Distribution | Taxonomic Identity; species occurrence | GOOS 2026b | Species populations | Species distribution | Species distributions of marine fishes |
| **Invasive alien species – zooplankton** | EMO BON UiT (Norway) | Detection of OSPAR-listed invasive taxa | Mitochondrial COI | Zooplankton Biomass and Diversity | Zooplankton Community Composition (taxon occurrence detection) | GOOS 2026e | Species populations | Species distribution | Species distributions of invasive alien marine taxa of European concern |
| **Invasive alien species – benthic invertebrates** | EMO BON UiT (Norway) | Detection of OSPAR-listed invasive taxa | Mitochondrial COI | Benthic Invertebrate Abundance and Distribution | Occurrence information relevant to the Abundance sub-variable; species distributions as derived product | GOOS 2026d | Species populations | Species distribution | Species distributions of invasive alien marine taxa of European concern |
| **Cetacean species detection** | CIIMAR (Portuguese Atlantic coast) | Species-level presence/absence and spatial detections of cetaceans | Mitochondrial 16S rRNA | Marine Mammal Abundance and Distribution | Presence/absence (species-specific) | GOOS 2026c | Species populations | Species distribution | Species distributions of marine mammals |
| **European anchovy molecular quantification** | NEREA / LTER-MC (Mediterranean) | Quantitative detection of a sentinel fish species | Mt-CytB ddPCR | Fish Abundance and Distribution | Taxonomic Identity; molecular proxy relevant to Abundance and/or Biomass | GOOS 2026b | Species populations | Species abundance | Species abundances of marine commercial fish species |

**Supplementary Table S2. Sampling and laboratory protocols used across the marine eDNA case studies.** Summary of field sampling, filtration, preservation, DNA extraction, PCR amplification, library preparation and sequencing. Primer sequences and amplicon lengths are provided in Supplementary Table S3; taxonomic reference databases and bioinformatic pipelines in Tables S4 and S5. Further methodological details are provided in the references.

| Dataset | Sampling method | Volume and filtration | Sample preservation | DNA extraction | PCR amplification and sequencing | Reference(s) |
| --- | --- | --- | --- | --- | --- | --- |
| **SOMLIT-Astan 18S-V4** | Niskin bottle; surface (1 m) seawater. | Sequential filtration of 5 L of seawater through a 3 µm polycarbonate membrane (47 mm), followed by a 0.22 µm Sterivex filter, yielding two size fractions: 0.2–3 µm and >3 µm. | Filters were preserved in 1.5 mL of lysis buffer and stored at −80 °C. | Enzymatic lysis with lysozyme (45 min at 37 °C), followed by proteinase K and SDS (1 h at 56 °C); phenol–chloroform extraction and silica-membrane purification using the NucleoSpin Plant II kit (Macherey-Nagel). DNA eluted in 100 µL of 1× TE buffer (pH 8). | **PCR:** Triplicate 25 µL reactions; (Phusion High-Fidelity master mix, 0.35 µM primers, 3% DMSO, 5 ng DNA). Cycling: 98 °C for 30 s; 10 cycles with annealing at 53 °C, followed by 15 cycles at 48 °C; final extension at 72 °C for 10 min. **Post-PCR processing:** Triplicate PCR products pooled, purified using NucleoSpin Gel and PCR Clean-Up (30 µL elution), and quantified with PicoGreen; approximately 1 µg of pooled amplicons submitted for sequencing. **Sequencing:** Illumina MiSeq (2 × 250 bp; five runs; Fasteris, Switzerland). | Caracciolo et al. (2022); Henry et al. (2025) |
| **NEREA 18S-V9** | Niskin bottles; surface and 40 m depths (only surface samples were used in this study). | Filtration of 0.5–2 L through 0.45 µm nitrocellulose membranes (47 mm) | Filters flash-frozen in liquid nitrogen and subsequently stored at −80 °C. | **Sep 2021–Jan 2023:** E.Z.N.A. Mollusc DNA Kit (Omega Bio-Tek), following manufacturer’s protocol; **Feb–Dec 2023:** Puregene Cell and Tissue Kit (Qiagen), using a modified bead-beating approach. | **PCR:** Triplicate 25 µL reactions with AmpliTaq Gold Fast master mix. Cycling: 95 °C for 10 min; 35 cycles of 94 °C for 45 s, 57 °C for 30 s and 68 °C for 90 s; final extension at 72 °C for 10 min. **Post-PCR processing:** Pooling of PCR triplicates, agarose-gel verification, AMPure XP bead purification, PicoGreen quantification and equimolar pooling. **Sequencing:** Illumina MiSeq paired-end (2 × 250 bp; GenomiX4Life, Italy). | Bellardini et al. (2024); D’Alelio et al. (2026) |
| **NEREA LTER-MC ddPCR** | LTER-MC subset (Jan 2020–Aug 2021). Niskin bottles; surface and 40 m depths (only surface samples were used in this study). | Filtration of 0.5–2 L through 0.45 µm nitrocellulose membranes (47 mm) | Filters flash-frozen in liquid nitrogen and subsequently stored at −80 °C. | E.Z.N.A. Mollusc DNA Kit (Omega Bio-Tek), following manufacturer’s protocol (Bellardini et al. 2024). | **ddPCR amplification:** Species-specific mitochondrial CytB assay targeting a 213 bp fragment. Reactions prepared using a total volume of 22 µL, containing 10 µL of 1× EvaGreen Supermix (Bio-Rad), 100 nM of each primer and 5 µL of 1:5 diluted eDNA extract, made up to volume with ultrapure sterilized water.. Droplets generated using the QX-200 Droplet Generator (Bio-Rad), by mixing 20 µL of reaction mixture with 70 µL of droplet generator oil (Bio-Rad), yielding up to 20,000 droplets per reaction. Cycling: initial denaturation at 95°C for 5 min; 45 cycles of denaturation at 94°C for 45 s and combined annealing/extension at 60°C for 60 s (ramp rate 1°C/s); final incubation at 4°C for 5 min and 90°C for 5 min; hold at 12°C.. **Post-PCR analysis:** Endpoint droplet fluorescence measured using the QX-200 Droplet Reader (Bio-Rad), followed by absolute DNA copy number concentration estimation using QuantaSoft software v.1.7.4.0917 (Bio-Rad). | Bellardini et al. (2024); Eliso et al. (2026a, 2026b) |
| **EMO BON UiT Mitochondrial 12S and COI** | Niskin bottle at 2 m depth. | At least 500 mL of seawater per 0.22 µm Sterivex filter, using three parallel filtration units. | Sterivex filters were transferred to labelled Falcon tubes and stored at −80 °C. | Modified DNeasy Blood & Tissue Kit (Qiagen) protocol for Sterivex filters, including proteinase K/Buffer ATL lysis (56 °C, 8–12 h), silica-column purification and elution in 75 µL Buffer AE. | **PCR:** Mitochondrial 12S rRNA (fish) and COI (broad eukaryotes) amplified separately in triplicate 20 µL reactions containing AmpliTaq Gold Master Mix (10 µL), BSA (0.16 µL), primer mix (2 µL) and DNA template (3 µL for 12S; 2 µL for COI). **Post-PCR processing:** Amplicon pooling, MinElute purification and Qubit quantification, followed by library preparation using the QIAseq One Step Amplicon Library Preparation Kit and AMPure bead cleanup. **Sequencing:** Illumina NovaSeq X Plus (2 × 150 bp paired-end) for 12S and Illumina NovaSeq 6000 (2 × 250 bp paired-end) for COI. | Præbel & Bitz-Thorsen (2026); Wangensteen et al. (2026a, 2026b, 2026c) |

| | | | | | | |
|---|---|---|---|---|---|---|
| **CIIMAR cetaceans Mitochondrial 16S** | Bucket-and-rope surface seawater collection. | 5 L collected; 1–3 L filtered immediately on board through 0.22 µm Sterivex with a peristaltic pump. | Sterivex filters flash-frozen in liquid nitrogen and stored at −80 °C. | DNeasy PowerWater Sterivex Kit (Qiagen); published coastal protocol increased vortex times to 10 min and included 5 min rest before final centrifugation. | **PCR:** Mitochondrial 16S rRNA amplification using a two-step PCR protocol (Table S3). First PCR performed in triplicate (10 µL reactions; Platinum SuperFi II polymerase, 0.5 µM primers, 0.8 mM dNTPs, 1× CES, 2 µL DNA template). Cycling: 98 °C for 30 s; 35 cycles of 98 °C for 10 s, 49 °C for 10 s and 72 °C for 30 s; final extension at 72 °C for 5 min. A second PCR incorporated sequencing indices (5 cycles; 60 °C annealing). **Post-PCR processing:** Triplicate PCR products pooled before indexing; indexed libraries purified using Mag-Bind RXNPure Plus magnetic beads (Omega Bio-tek). **Sequencing:** Illumina MiSeq (2 × 300 bp paired-end; AllGenetics & Biology, Spain). | Afonso et al. (2026) |

**Supplementary Table S3. Primer combinations used across the eDNA case studies.** Primer names, nucleotide sequences, targeted gene regions, expected fragment sizes, and references for the eDNA metabarcoding and ddPCR assays used in this study.

| Dataset | Individual primer names<br>(F and R) | F-primer (5′–3′) | R-primer (5′–3′) | Marker gene | Target group | Fragment size (bp) | Reference(s) |
|---|---|---|---|---|---|---|---|
| **SOMLIT-Astan** | F: TAReuk454FWD1 (V4F)<br>R: TAReukREV3 (V4R) | CCAGCASCYGCGGTAATTCC | ACTTTCGTTCTTGATYRA | 18S (V4) rRNA | Eukaryotes | ~380 | Stoeck et al. (2010) |
| **NEREA LTER-MC / Sarno** | F: Euk1391f<br>R: EukBr | GTACACACCGCCCGTC | TGATCCTTCTGCAGGTTCACCTAC | 18S (V9) rRNA | Eukaryotes | ~128 | Amaral-Zettler et al. (2009); Stoeck et al. (2010) |
| **EMO BON UiT** | F: MiFish-U-F (UiT mod.)<br>R: MiFish-U-R | GCCGGTAAAACTCGTGCCAGC | CATAGTGGGGTATCTAATCCCAGTTTG | Mitochondrial 12S | Fishes / vertebrates | 163–185 | Miya et al. (2015) |
| **EMO BON UiT** | F: mlCOIintF-XT<br>R: jgHCO2198 | GGWACWRGWTGRACWITITAYCCYCC | TAIACYTCIGGRTGICCRAARAAYCA | Mitochondrial COI | Eukaryotes | 313 | Geller et al. (2013); Wangensteen et al. (2018) |
| **CIIMAR cetaceans** | F: MarVer3F (modified)<br>R: MarVer3R | AGACGAGAAGACCCTATG | GGATTGCGCTGTTATCCC | Mitochondrial 16S | Vertebrates (cetaceans) | ~245 | Valsecchi et al. (2020); Afonso et al. (2026) |
| **NEREA LTER-MC ddPCR** | F: MT-CytB Fw1<br>R: MT-CytB Rev1 | GCTACCGCTTTCTCGTCAGT | CCCAACGAAGGCAGTCATCA | MT-CytB | *Engraulis encrasicolus* | 213 | Eliso et al. (2026a, 2026b) |

**Supplementary Table S4.** Reference databases used for taxonomic assignment of eDNA metabarcoding sequences, including target groups, versions and relevant limitations.

| Dataset | Reference database | Marker gene | Target group | Version / release | Website / reference | Relevant limitations |
|---|---|---|---|---|---|---|
| **SOMLIT-Astan** | PR2 (Protist Ribosomal Reference database) | 18S-V4 | Eukaryotes, particularly protists and phytoplankton | v5.0.0. | pr2-database.org; Guillou et al. (2013) | Uneven species-level resolution and reference sequence coverage. |
| **NEREA LTER-MC / Sarno** | PR2 | 18S-V9 | Eukaryotes, particularly protists and phytoplankton | v4.14 | pr2-database.org; Guillou et al. (2013) | Short V9 region may limit discrimination among closely related taxa. |
| **EMO BON UiT** | NCBI Nucleotide (nt), full database | Mitochondrial 12S | Fishes / vertebrates | downloaded on January 26th 2024 | ncbi.nlm.nih.gov/nucleotide; | Incomplete taxonomic coverage; limited discrimination among closely related fishes. |
| **EMO BON UiT** | Local curated NCBI/BOLD-derived database | Mitochondrial COI | Metazoans | downloaded on October 2022 | ncbi.nlm.nih.gov/nucleotide; https://www.boldsystems.org/; Sigsgaard et al. (2026) | Uneven reference coverage, especially for poorly characterised marine invertebrates. |
| **CIIMAR cetaceans** | Local database derived from NCBI Nucleotide | Mitochondrial 16S | Cetaceans | v1.0.0 | ncbi.nlm.nih.gov/nucleotide; Afonso et al. (2026) | Incomplete reference coverage and ambiguity among closely related species. |

**Supplementary Table S5. Bioinformatic pipelines and tools used for eDNA sequence processing**. Overview of the sequence processing, denoising and taxonomic assignment workflows used across the four metabarcoding case studies. All workflows produce amplicon sequence variants (ASVs).

| Dataset | Marker gene | Pipeline / software | Sequence processing and denoising | Taxonomic assignment | Reference database |
| --- | --- | --- | --- | --- | --- |
| **SOMLIT-Astan** | 18S-V4 | Cutadapt; DADA2 | Adapter/primer trimming, quality filtering, denoising, chimera removal and ASV inference | DADA2 classifier | PR2 v5.0.0 |
| **NEREA LTER-MC / Sarno** | 18S-V9 | Cutadapt; DADA2 | Adapter/primer trimming, quality filtering, denoising, chimera removal and ASV inference | BLAST-based consensus taxonomy (5 hits) | PR2 v4.14 |
| **EMO BON UiT** | Mitochondrial 12S | MetaBarFlow (Cutadapt; sickle; DADA2; BLASTn) | Adapter/primer trimming, quality filtering, denoising, chimera removal and ASV inference | BLAST-based classification / LCA | NCBI Nucleotide (nt), full database |
| **EMO BON UiT** | Mitochondrial COI | MetaBarFlow (Cutadapt; sickle; DADA2; BLASTn) | Adapter/primer trimming, quality filtering, denoising, chimera removal and ASV inference | BLAST-based classification / LCA | Local NCBI and BOLD-derived database |
| **CIIMAR cetaceans** | Mitochondrial 16S | Cutadapt v3.5; DADA2; BLASTn v2.13.0+ | Adapter/primer trimming, quality filtering, denoising and chimera removal | BLASTn sequence similarity, with LCA fallback for ambiguous assignments | Local NCBI-derived database |
