## Supplementary Figures for "From eDNA Observations to Essential Variables and Policy-Relevant Indicators for Marine Biodiversity Monitoring"

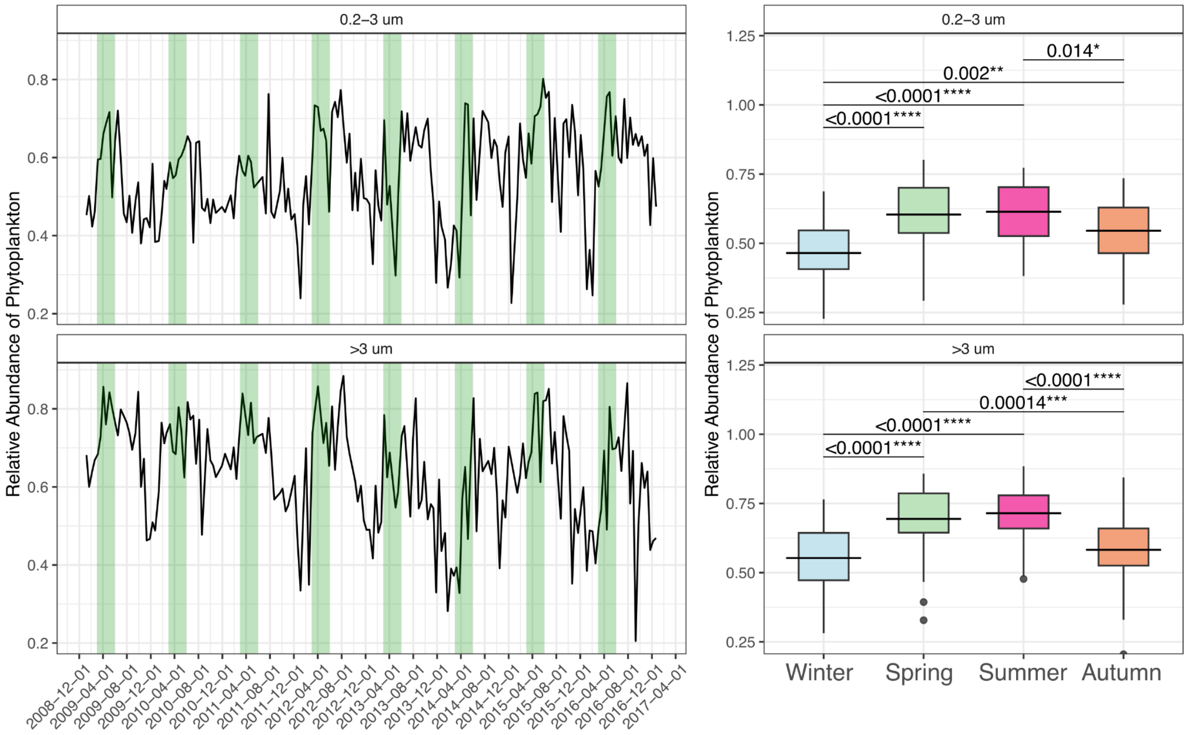


**Figure S1. Phytoplankton relative abundance time series at SOMLIT-Astan (2008-2016).** Monthly trajectories of phytoplankton relative abundance, calculated relative to total protist reads, for the 0.2-3 µm and >3 µm size fractions derived from 18S-V4 eDNA metabarcoding (left panels). Boxplots (right panels) show seasonal differences in phytoplankton relative abundance, assessed using the Kruskal–Wallis test followed by Bonferroni-adjusted Dunn’s post hoc test. Significant pairwise differences are indicated above the boxplots. Green bars indicate the spring period.

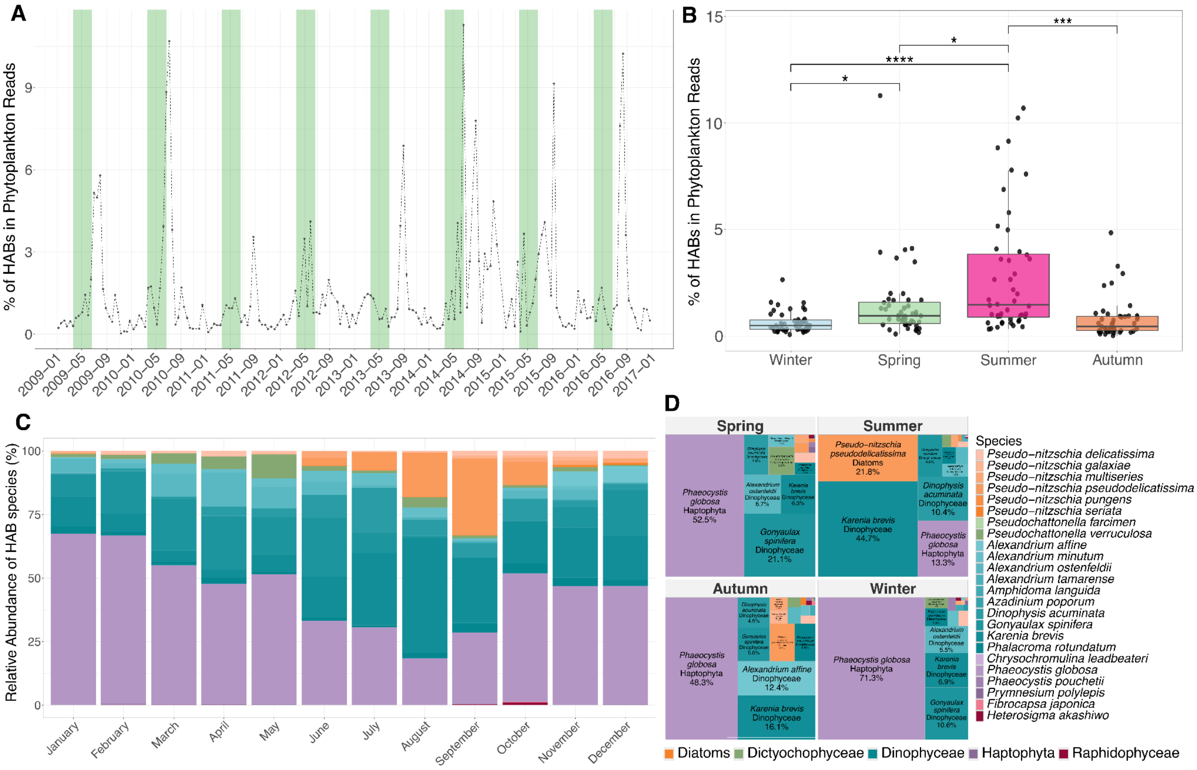


**Figure S2. Seasonal dynamics and species-level taxonomic composition of harmful algal bloom (HAB) taxa at SOMLIT-Astan (2009–2016).** (**A**) Time series of HAB relative abundance, expressed as the percentage of phytoplankton reads assigned to HAB taxa using 18S-V4 eDNA metabarcoding. Green shaded areas indicate the spring period. (**B**) Seasonal distribution of HAB relative abundance, with significant differences between seasons assessed using the Kruskal–Wallis test ($p < 0.001$), followed by Bonferroni-adjusted Dunn’s post hoc test. Significant pairwise differences are indicated above the boxplots. (**C**) Monthly relative abundance of HAB species, illustrating seasonal changes in community composition. (**D**) Treemaps showing the relative contribution of HAB species in each season, highlighting shifts in dominant taxa.

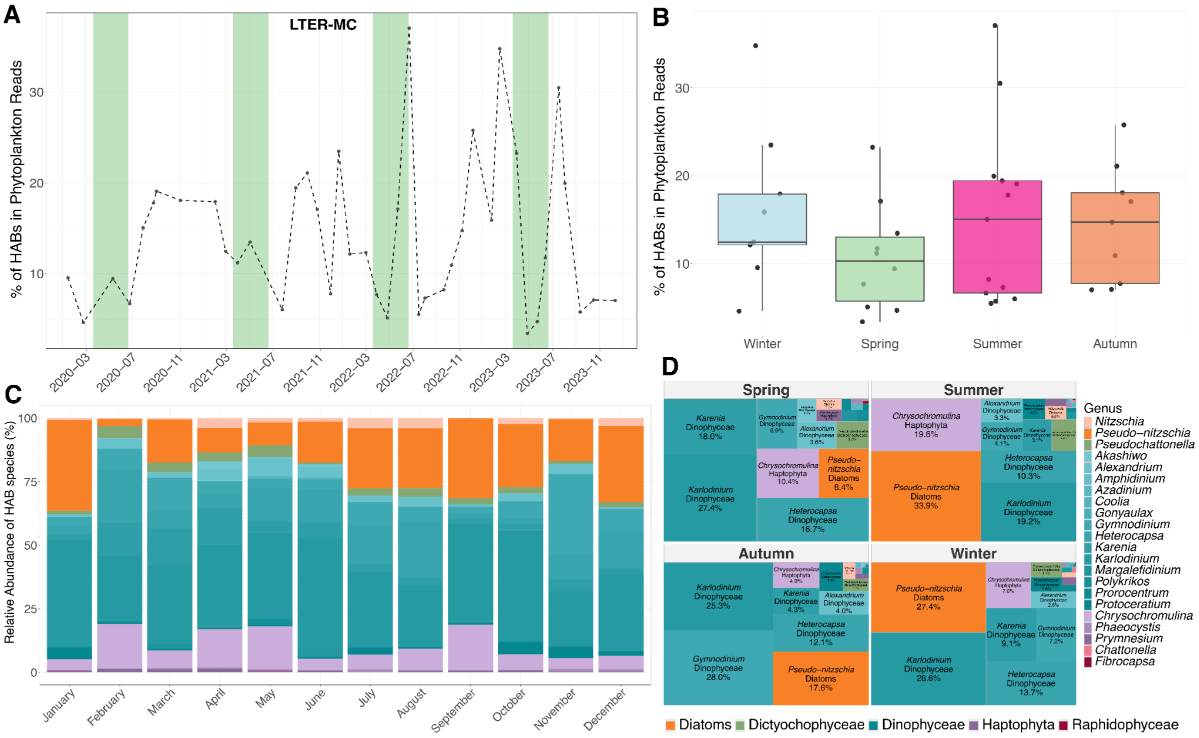


**Figure S3. Seasonal dynamics and genus-level taxonomic composition of harmful algal bloom (HAB) taxa at NEREA Mare Chiara (2020–2023).** (**A**) Time series of HAB relative abundance, expressed as the percentage of phytoplankton reads assigned to HAB genera using 18S-V9 eDNA metabarcoding. Green shaded areas indicate the spring period. (**B**) Seasonal distribution of HAB relative abundance, no significant differences between seasons were found (Kruskal-Wallis, *p-value* $> 0.05$). (**C**) Monthly relative abundance of HAB genera, illustrating seasonal changes in community composition. (**D**) Treemaps showing the relative contribution of HAB genera in each season, highlighting shifts in dominant taxa.

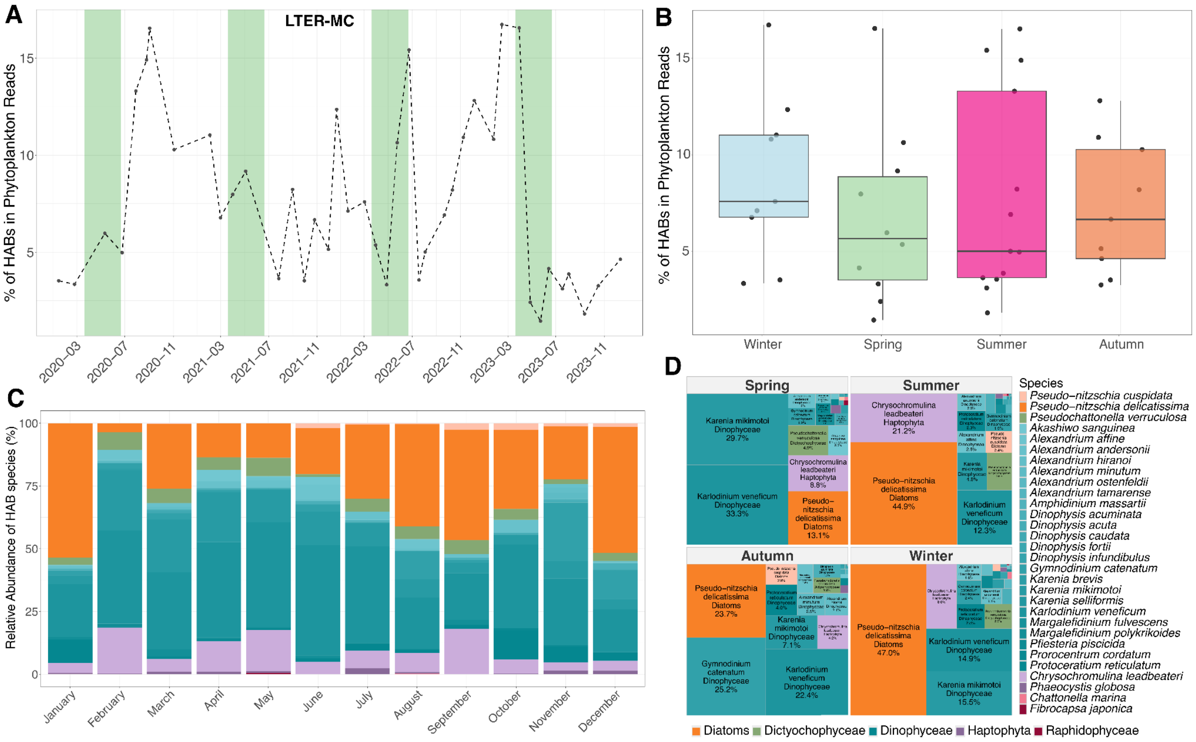



**Figure S4. Seasonal dynamics and species-level taxonomic composition of harmful algal bloom (HAB) taxa at NEREA Mare Chiara (2020–2023).** (**A**) Time series of HAB relative abundance, expressed as the percentage of phytoplankton reads assigned to HAB taxa using 18S-V9 eDNA metabarcoding. Green shaded areas indicate the spring period. (**B**) Seasonal distribution of HAB relative abundance. (**C**) Monthly relative abundance of HAB species, illustrating seasonal changes in community composition. (**D**) Treemaps showing the relative contribution of HAB species during each season, highlighting shifts in dominant taxa.

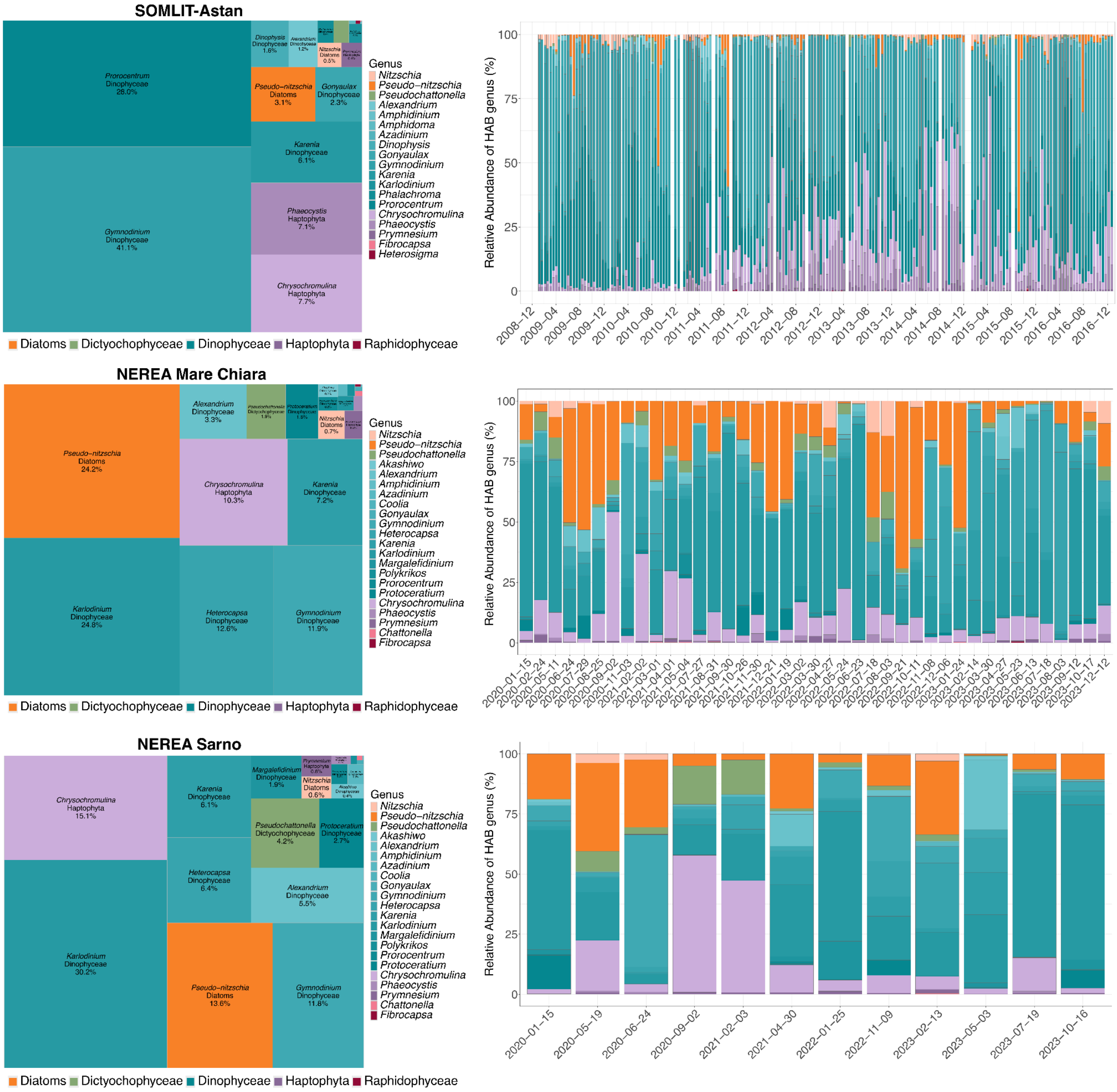


**Figure S5. Genus-level taxonomic composition and temporal dynamics of harmful algal bloom (HAB) taxa across three coastal time-series.** Treemaps (left panels) show the overall relative contribution of HAB genera across the complete monitoring periods, while stacked barplots (right panels) illustrate temporal changes in HAB community composition at SOMLIT-Astan (18S-V4), NEREA LTER MareChiara (18S-V9), and NEREA Sarno (18S-V9). Relative abundances are expressed as the percentage of reads assigned to each HAB genera relative to total HAB reads. Colors distinguish major taxonomic groups, with different shades representing individual genera.

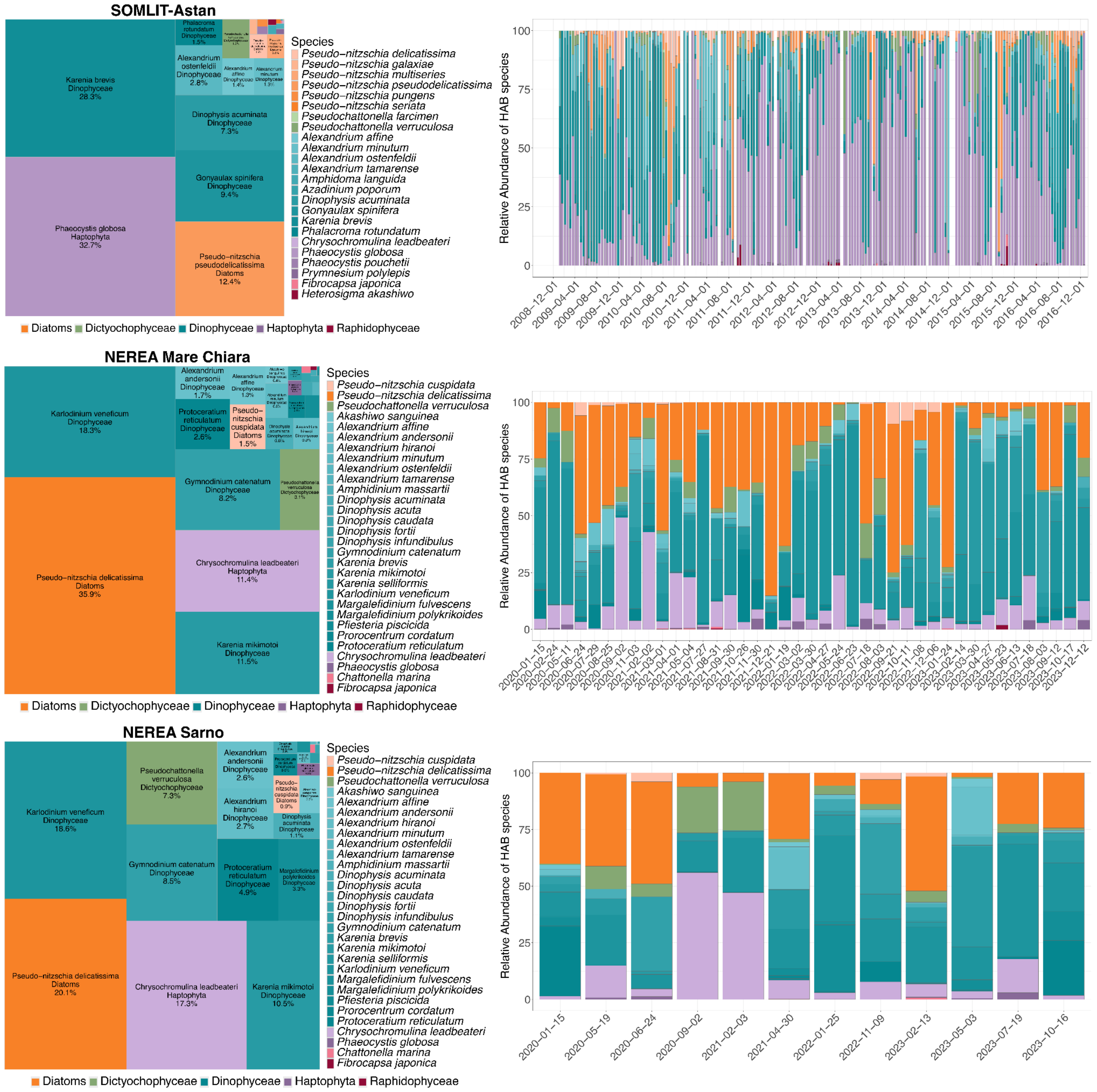


**Figure S6. Species-level taxonomic composition and temporal dynamics of harmful algal bloom (HAB) taxa across three coastal time-series.** Treemaps (left panels) show the overall relative contribution of HAB species across the complete monitoring periods, while stacked barplots (right panels) illustrate temporal changes in HAB community composition at SOMLIT-Astan (18S-V4), NEREA LTER MareChiara (18S-V9), and NEREA Sarno (18S-V9). Relative abundances are expressed as the percentage of reads assigned to each HAB species relative to total HAB reads. Colors distinguish major taxonomic groups, with different shades representing individual species.

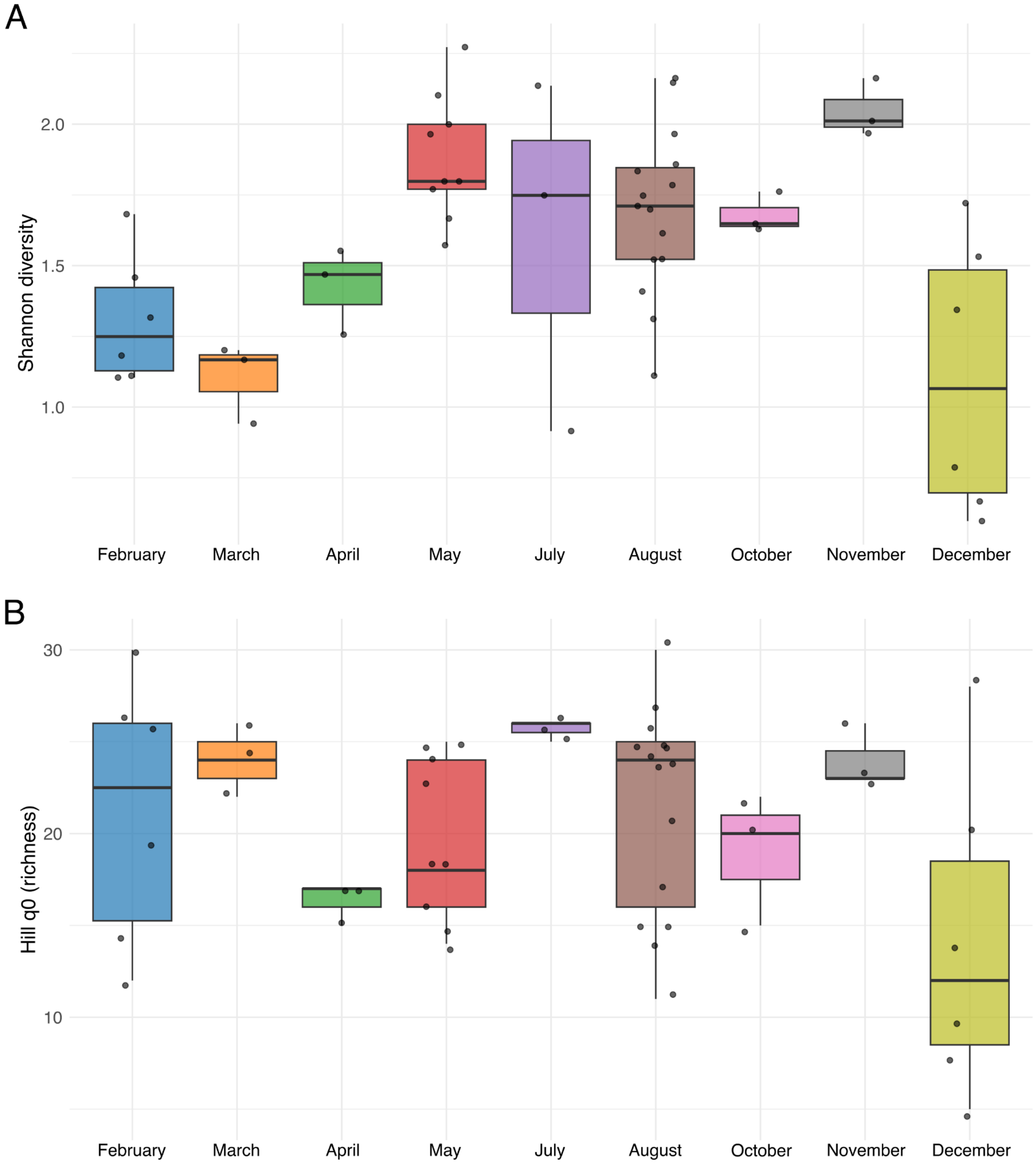


**Figure S7. Monthly patterns of fish diversity at the EMO BON UiT genomic observatory.** Boxplots of (**A**) Shannon diversity index and (**B**) species richness by month, derived from 12S eDNA metabarcoding. These panels illustrate the Fish Species Composition EOV sub-variable and derived diversity indices.

**Figure S8. Detection of the invasive bryozoan *Schizoporella japonica* at the EMO BON UiT observatory (ESC68N, green triangle) via cytochrome oxidase unit I (COI) metabarcoding.** Maps show known occurrences from (**A**) iNaturalist and (**B**, **C**) GBIF, with

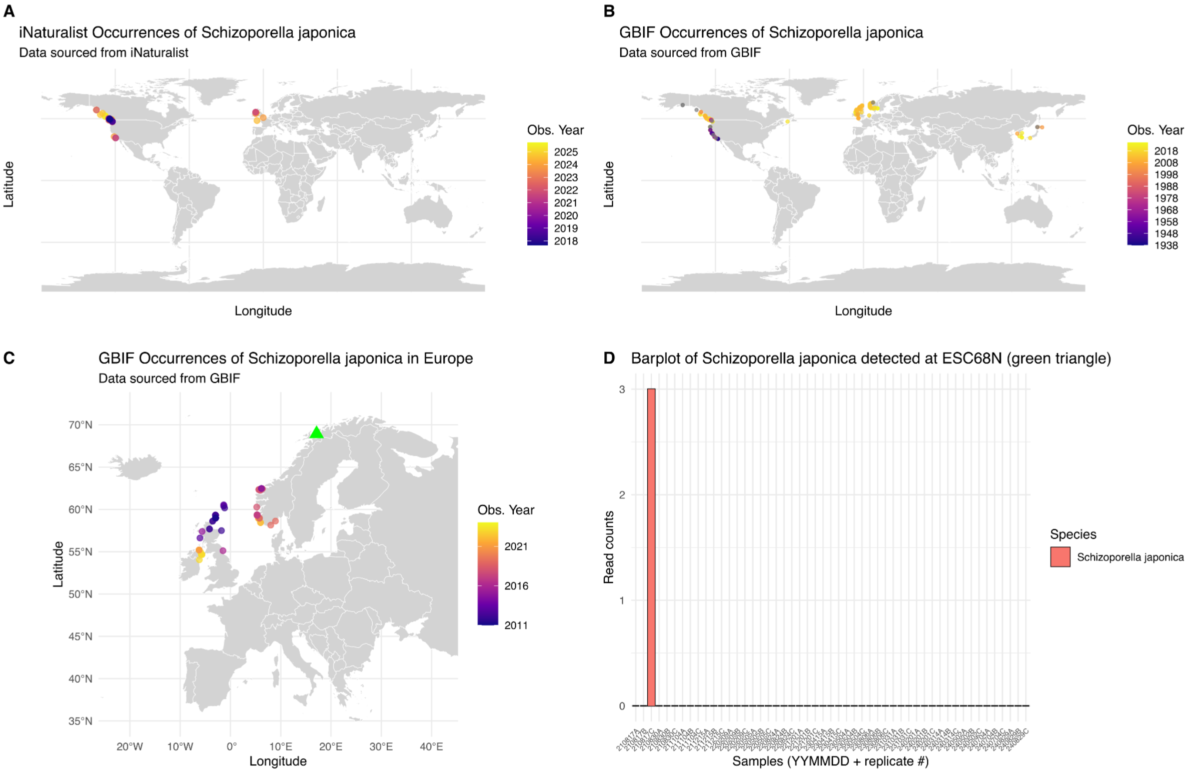


the green triangle in (C) indicating the ESC68N sampling station. Barplot (**D**) shows read counts of this OSPAR-listed invasive species in ESC68N samples over time.

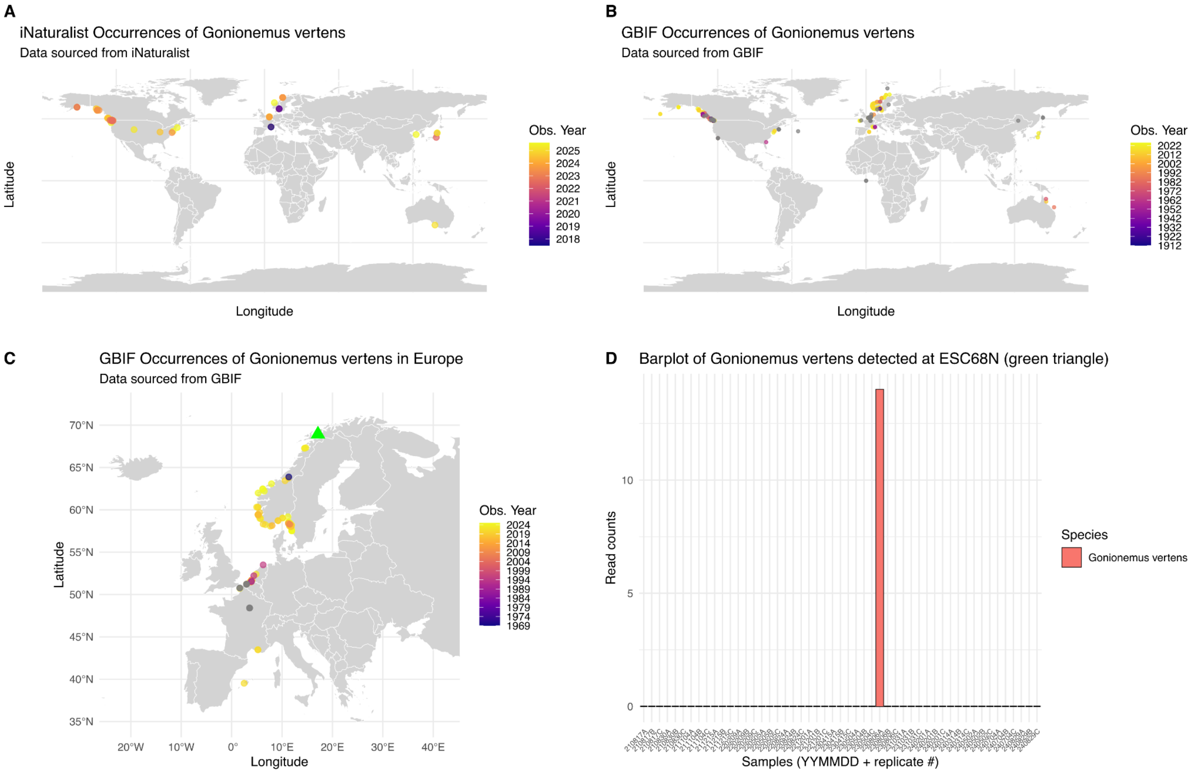


**Figure S9. Detection of the invasive clinging jellyfish *Gonionemus vertens* at the EMO BON UiT observatory (ESC68N, green triangle) via cytochrome oxidase unit I (COI) metabarcoding.** Maps show known occurrences from (**A**) iNaturalist and (**B**, **C**) GBIF, with the green triangle in (C) indicating the ESC68N sampling station. Barplot (**D**) shows read counts of this OSPAR-listed invasive species in ESC68N samples over time.

**Figure S10. Detection of the Atlantic halibut *Hippoglossus hippoglossus*, classified as Vulnerable (VU) on the IUCN Red List, at the EMO BON UiT observatory using mitochondrial 12S eDNA metabarcoding.** Maps show known occurrences from (**A**)

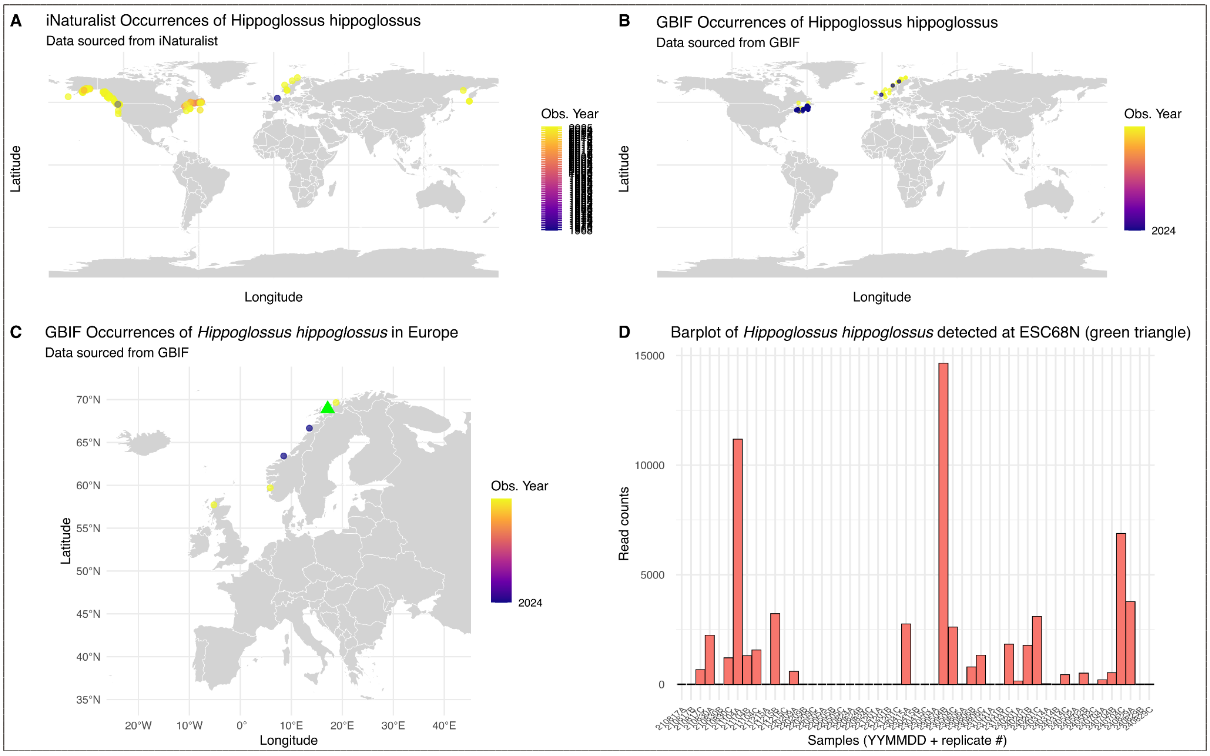


iNaturalist and (**B, C**) GBIF, with the green triangle in (C) indicating the ESC68N sampling station. Barplot (**D**) shows read counts of *H. hippoglossus* in ESC68N samples over time.

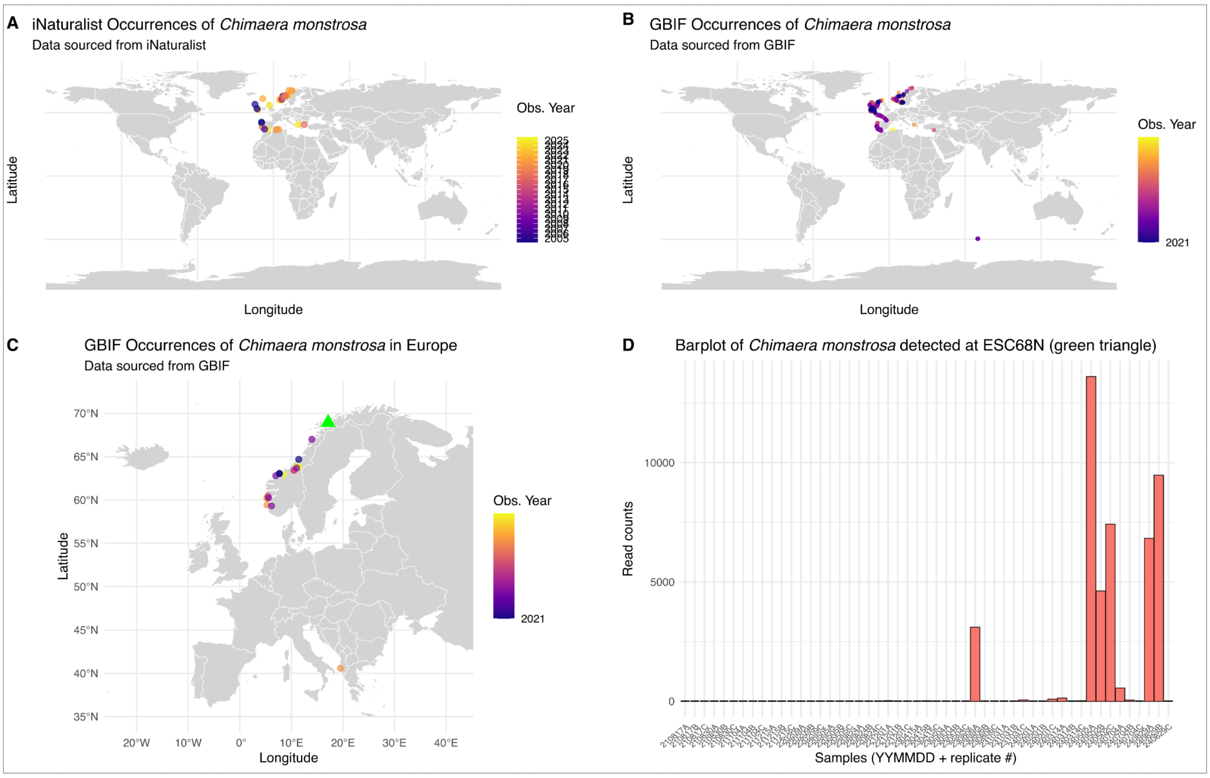


**Figure S11. Detection of the rabbitfish *Chimaera monstrosa*, classified as Near Threatened (NT) on the IUCN Red List, at the EMO BON UiT observatory using mitochondrial 12S eDNA metabarcoding.** Maps show known occurrences from (**A**) iNaturalist and (**B, C**) GBIF, with the green triangle in (C) indicating the ESC68N sampling station. Barplot (**D**) shows read counts of *C. monstrosa* in ESC68N samples over time.

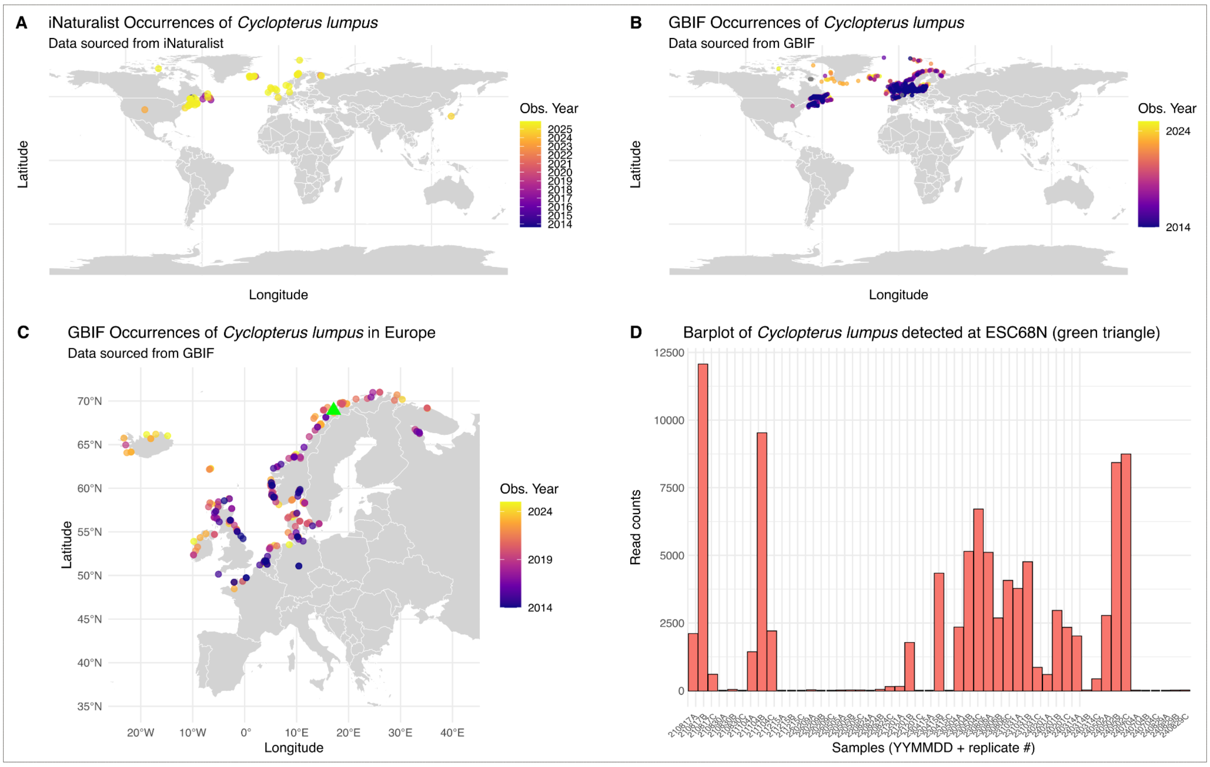



**Figure S12. Detection of the lumpfish *Cyclopterus lumpus*, classified as Near Threatened (NT) on the IUCN Red List, at the EMO BON UiT observatory using mitochondrial 12S eDNA metabarcoding.** Maps show known occurrences from (**A**) iNaturalist and (**B, C**) GBIF, with the green triangle in (C) indicating the ESC68N sampling station. Barplot (**D**) shows read counts of *C. lumpus* in ESC68N samples over time.

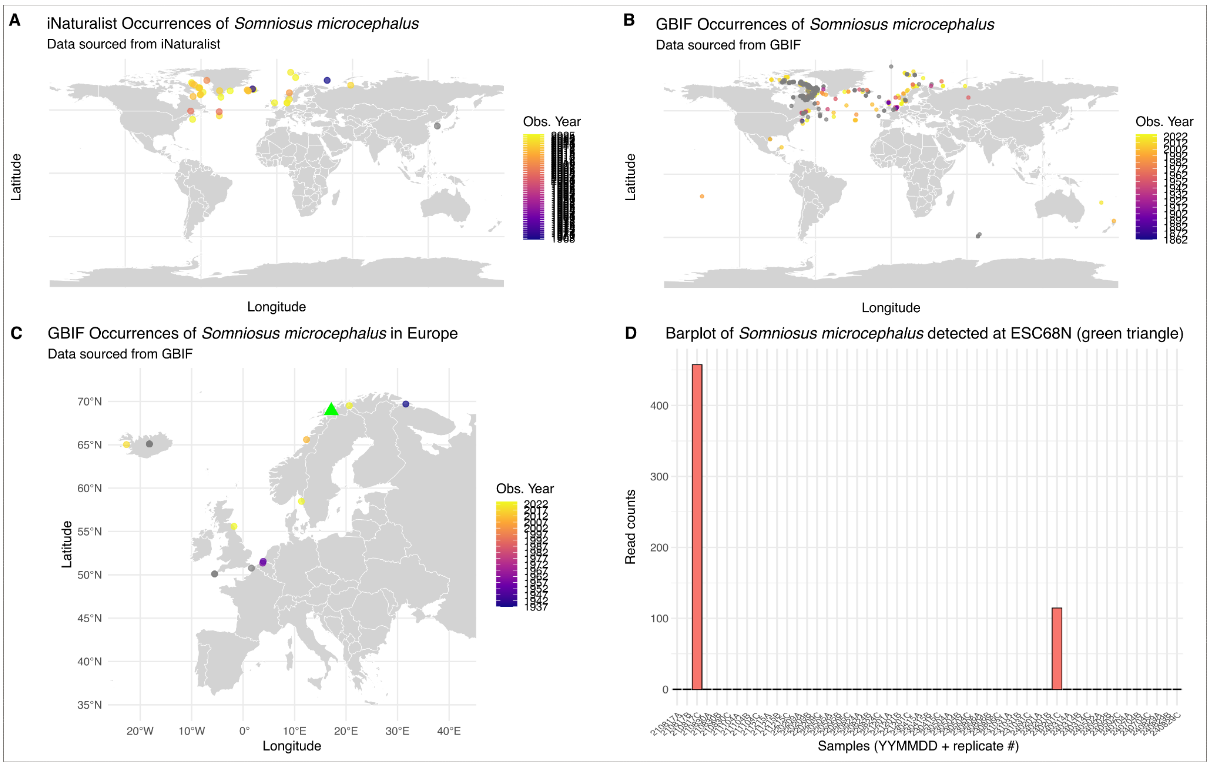


**Figure S13. Detection of the Greenland shark *Somniosus microcephalus*, classified as Near Threatened (NT) on the IUCN Red List, at the EMO BON UiT observatory using mitochondrial 12S eDNA metabarcoding.** Maps show known occurrences from (**A**) iNaturalist and (**B, C**) GBIF, with the green triangle in (C) indicating the ESC68N sampling station. Barplot (**D**) shows read counts of *S. microcephalus* in ESC68N samples over time.

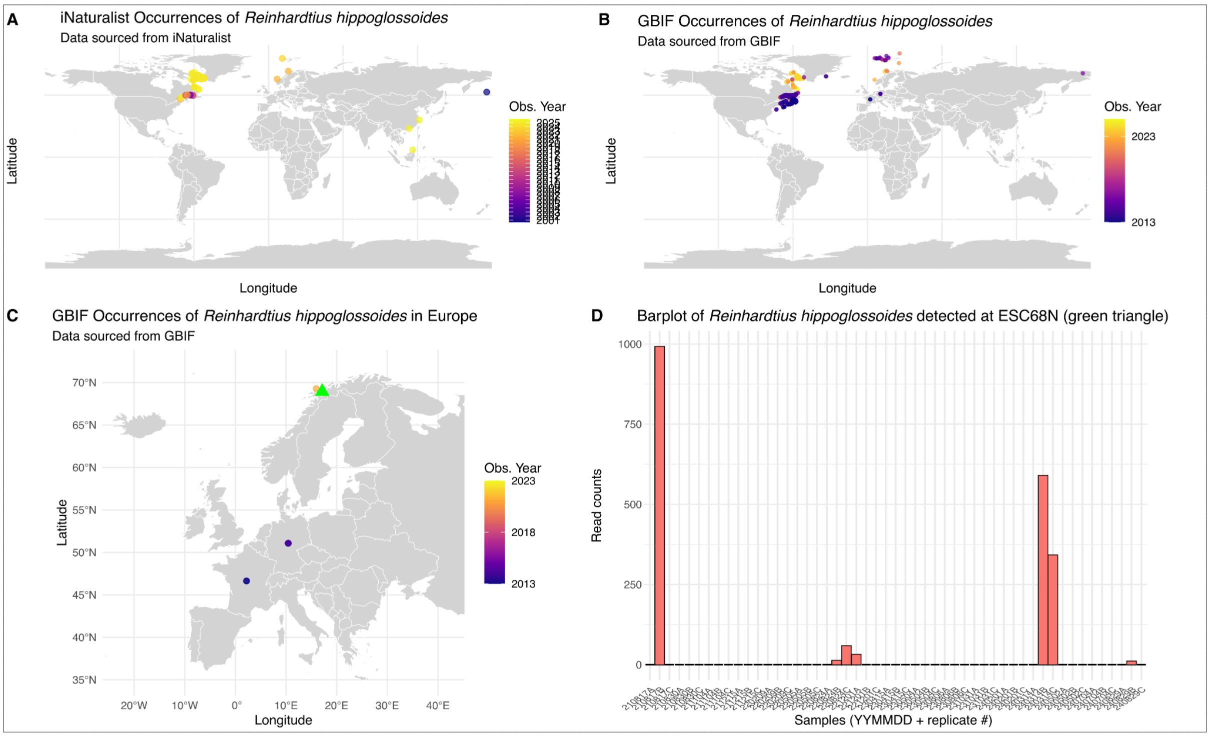


**Figure S14. Detection of the Greenland halibut *Reinhardtius hippoglossoides*, classified as Near Threatened (NT) on the IUCN Red List, at the EMO BON UiT observatory using mitochondrial 12S eDNA metabarcoding.** Maps show known occurrences from (**A**) iNaturalist and (**B, C**) GBIF, with the green triangle in (C) indicating the ESC68N sampling station. Barplot (**D**) shows read counts of *R. hippoglossoides* in ESC68N samples over time.

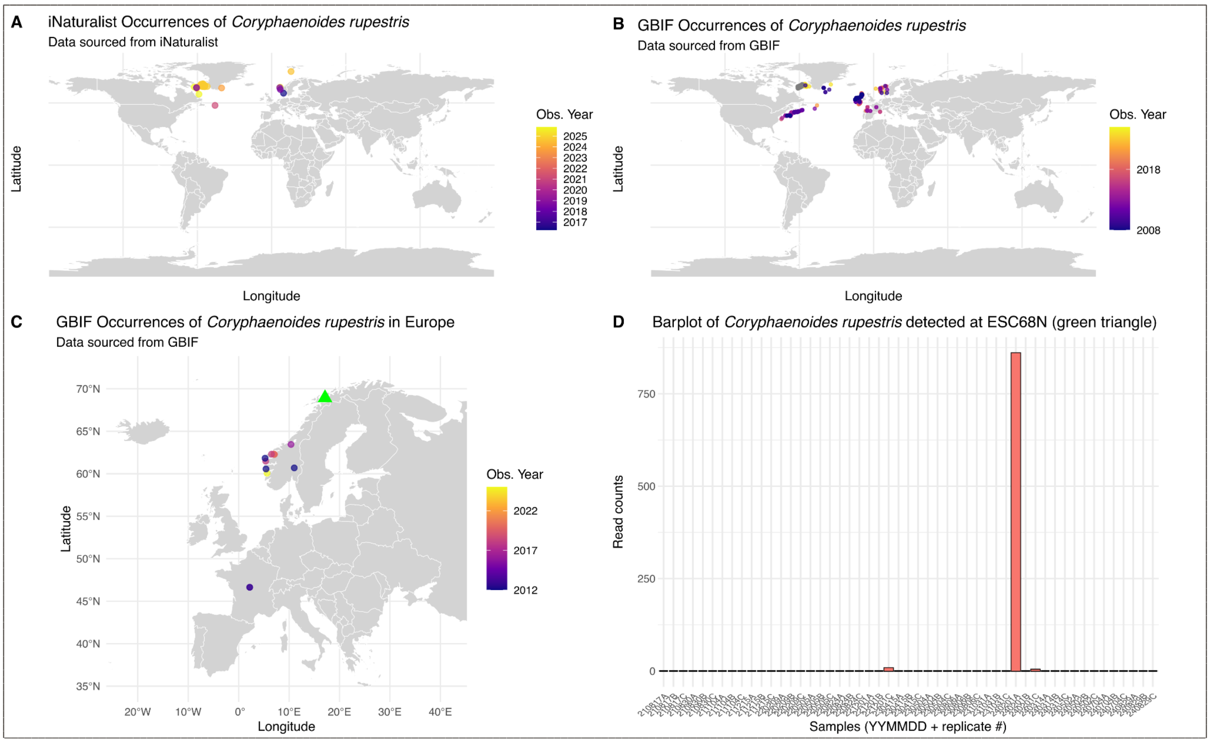


**Figure S15. Detection of the roundnose grenadier *Coryphaenoides rupestris*, classified as**

**Endangered (EN) on the IUCN Red List, at the EMO BON UiT observatory using mitochondrial 12S eDNA metabarcoding.** Maps show known occurrences from (**A**) iNaturalist and (**B, C**) GBIF, with the green triangle in (C) indicating the ESC68N sampling station. Barplot (**D**) shows read counts of *C. rupestris* in ESC68N samples over time.
